# Weak ligase-substrate complexes as templates for molecular glue discovery

**DOI:** 10.64898/2026.12.22.776049

**Authors:** Niamh O’Malley, Alexandru-Nicolae Popescu, John Hellicar, Juan B. Rodríguez-Molina, Michael Howell, Luca Carlino, Radoslav I. Enchev

## Abstract

Molecular glue degraders induce proximity between target proteins and E3 ubiquitin ligases, yet their discovery remains largely empirical. Identifying compatible protein pairs and potential glue-binding sites without prior ligand information remains challenging. Here, we describe a structure-first strategy for molecular glue discovery based on identifying ligandable pockets within pre-existing protein-protein interfaces. We applied this approach to the interaction between the CRL4^DCAF15^ ubiquitin ligase and its substrate RBM39. Using cryo-electron microscopy, we determined structures of apo CRL4^DCAF15^ and its unliganded complex with RBM39 at 2.96 and 3.08 Å resolution, respectively. Mild chemical crosslinking enabled structural characterisation of this weak and conformationally heterogeneous complex. Molecular dynamics simulations and pocket analysis identified a ligandable pocket at the DCAF15-RBM39 interface, which was targeted by virtual screening. Experimental evaluation of 149 selected compounds using a TR-FRET recruitment assay recovered E7820, a known RBM39-recruiting molecular glue. We also identified BZ-1, a chemically distinct compound with a weak, concentration-dependent TR-FRET response consistent with RBM39 recruitment. These findings demonstrate that an experimentally determined compound-free ligase-substrate complex can provide a template for molecular glue screening.

## Introduction

Rather than blocking the activity of a protein, targeted protein degradation removes it altogether by redirecting the ubiquitin-proteasome system. Molecular glue degraders achieve this by stabilising interactions between target proteins and E3 ubiquitin ligases using a single small molecule. However, their discovery remains largely serendipitous, and only a small fraction of human E3 ligases have been exploited for targeted degradation^1-3^. Developing strategies to identify molecular glues prospectively for defined protein pairs therefore remains a major challenge.

Some molecular glues create neomorphic interactions that would not otherwise form; immunomodulatory drugs, for example, recruit neo-substrates to cereblon^4^. Others strengthen interactions that already exist, typically weak or transient ones^5^. Where there is a pre-existing interaction, its interface can be probed for a ligandable pocket. Prospective routes to molecular glues are beginning to appear, from ternary complex modelling and protein-surface engineering to phenotypic screens and the mining of deposited structures for pockets beside interfaces^6-10^. An important practical barrier is obtaining structures of weak, compound-free complexes with sufficient interface detail for screening. Incomplete occupancy and conformational heterogeneity make such complexes particularly challenging for cryo-electron microscopy (cryo-EM).

Here, we develop a structure-first approach to molecular glue discovery using the interaction between the cullin-RING ligase CRL4^DCAF15^ and RBM39. These proteins associate in the absence of compound, with a reported affinity in the low micromolar range^11^, while aryl sulfonamides such as E7820 promote their interaction and induce RBM39 degradation^12-15^. We determined cryo-EM structures of apo CRL4^DCAF15^ and its unliganded complex with RBM39, using mild chemical crosslinking to improve resolution of the weakly associated complex. Molecular dynamics simulations and pocket analysis identified a ligandable pocket within the pre-existing interface, which was targeted by virtual screening of a chemically diverse library. Experimental evaluation using a time-resolved FRET (TR-FRET) recruitment assay recovered E7820 and identified a weaker candidate recruiter from an unrelated chemotype. Together, these results show that the experimentally determined, compound-free complex of a weakly associated ligase-substrate pair can reveal an interfacial pocket suitable for molecular glue screening.

## Results

### Cryo-EM structures of apo CRL4^DCAF15^ and its complex with RBM39

Three samples were examined: the ligase alone, the ligase with RBM39, and the same mixture crosslinked before vitrification (Fig. 1a). We first determined the cryo-EM structure of apo CRL4^DCAF15^ (Fig. 1b, Supplementary Fig. 1 and Table 1). Although density for the CUL4B-RBX1 module was evident, its variable orientation relative to the DDB1-DDA1-DCAF15 subcomplex limited global refinement. Focused local refinement of the latter yielded a reconstruction at 2.96 Å resolution, which we used as the reference state for the unbound receptor.

**Table 1.** Cryo-EM data collection, refinement and validation statistics.

|  | **Apo CRL4<sup>DCAF15</sup>** | **Crosslinked<br>(+RBM39-RRM2)** | **Mass action<br>(+RBM39-RRM2)** |
|---|---|---|---|
| **Data collection and processing** |  |  |  |
| Microscope | Titan Krios | Titan Krios | Titan Krios |
| Voltage (kV) | 300 | 300 | 300 |
| Magnification | x130,000 | x130,000 | x130,000 |
| Detector | Falcon 4i | Falcon 4i | Falcon 4i |
| Electron exposure (e−/Å<sup>2</sup>) | 44 | 44 | 30 |
| Defocus range (µm) | -1.5 to -2.7 | -1.5 to -2.7 | -1.5 to -2.7 |
| Pixel size (Å) | 0.95 | 0.95 | 0.95 |
| Symmetry imposed | C1 | C1 | C1 |
| Micrographs collected | 19,914 | 26,743 | 21,670 |
| Initial particle images (no.) | 1,997,929 | 2,364,722 | 5,237,170 |
| Final particle images (no.) | 322,050 | 89,007 | 44,049 |
| Map resolution (Å), FSC 0.143 | 2.96 | 3.08 | 3.32 |
| Map resolution range (Å) | 2.56-4.87 | 2.68-5.84 | 3.00-7.00 |
| **Refinement** |  |  |  |
| Initial model used | 6UE5 | Apo model + 7Q33 |  |
| Model resolution (Å), FSC 0.5 | 3.1 | 3.3 |  |
| Map sharpening B factor (Å<sup>2</sup>) | 119.2 | 106.1 |  |
| **Model composition** |  |  |  |
| Chains | 3 | 4 |  |
| Non-hydrogen atoms | 9,485 | 10,079 |  |
| Protein residues | 1,267 | 1,332 |  |
| Ligands | 0 | 0 |  |
| **B factors (Å<sup>2</sup>)** |  |  |  |
| Protein, min/max/mean | 3.7 / 144.0 / 50.4 | 15.1 / 181.5 / 64.5 |  |
| **R.m.s. deviations** |  |  |  |
| Bond lengths (Å) | 0.002 | 0.002 |  |
| Bond angles (°) | 0.448 | 0.423 |  |
| **Validation** |  |  |  |
| MolProbity score | 1.48 | 0.99 |  |
| Clashscore | 3.80 | 2.19 |  |
| Poor rotamers (%) | 1.36 | 0.78 |  |
| CaBLAM outliers (%) | 2.57 | 1.81 |  |
| Correlation coefficient, CC (mask) | 0.87 | 0.86 |  |
| **Ramachandran plot** |  |  |  |
| Favoured (%) | 96.69 | 98.00 |  |
| Allowed (%) | 3.31 | 2.00 |  |
| Disallowed (%) | 0.00 | 0.00 |  |

**Figure 1.**
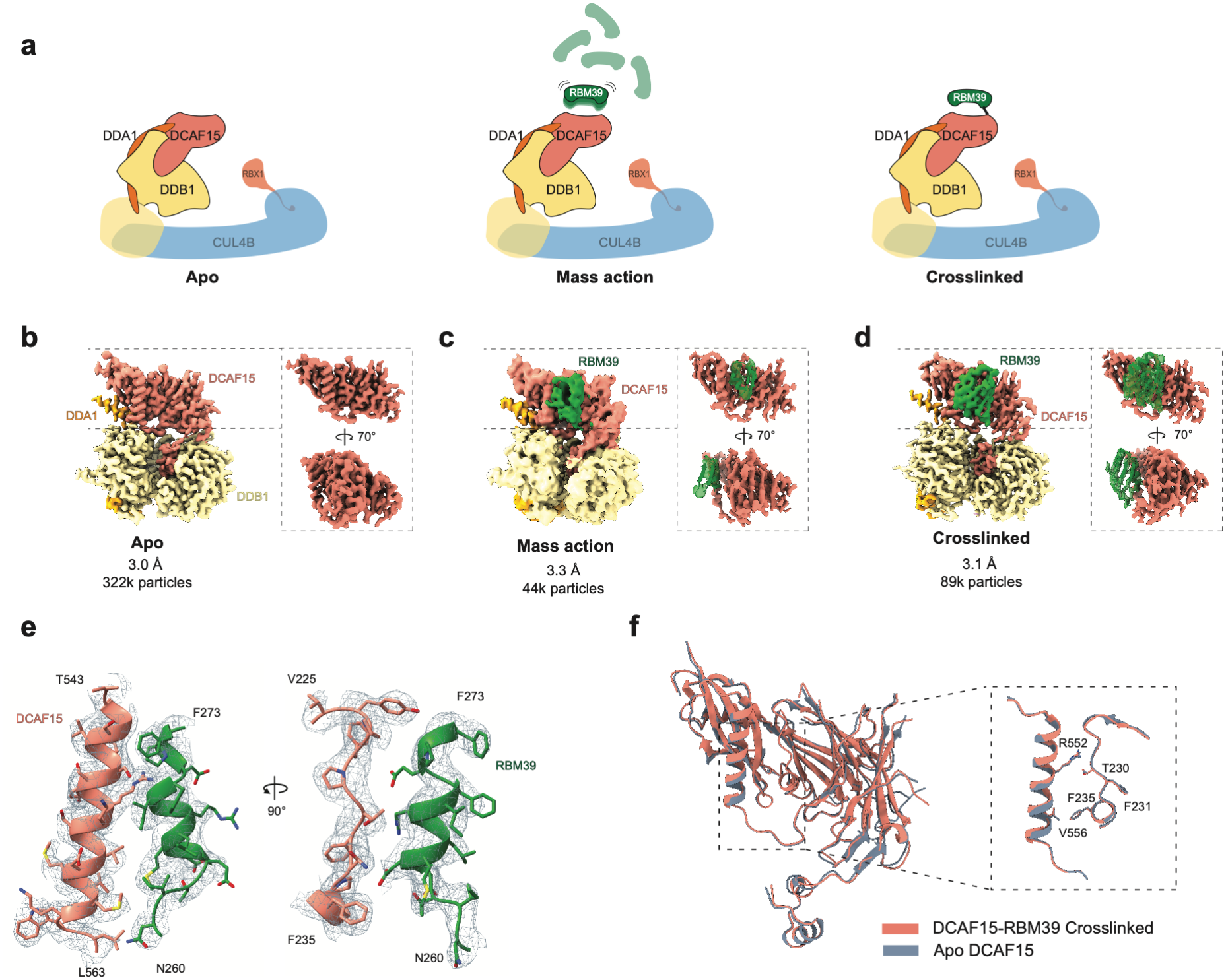
Cryo-EM structures of CRL4^DCAF15^ in the presence and absence of RBM39. **a** Sample conditions used for structure determination. Left, the ligase alone (apo). Centre, RBM39 RRM2 added in 10-fold molar excess without crosslinker (mass action); unbound RBM39 is shown in pale green. Right, the same mixture treated with BS3 before vitrification (crosslinked). **b-d** Sharpened cryo-EM maps coloured by subunit: DCAF15 salmon, DDB1 yellow, DDA1 orange, RBM39 green. Insets show the DCAF15-RBM39 region viewed after a 70° rotation about the axis indicated. Global resolution and the number of particles contributing to each reconstruction are given below each map. RBM39 density is contoured independently from DCAF15 for visualisation. Density for RBM39 is present in both the mass-action and crosslinked maps and absent from the apo map. **e** Map density at and around the DCAF15-RBM39 interface, shown as a mesh contoured around the refined model of the crosslinked complex, in two orientations related by a 90° rotation. Side chains are shown for residues forming the interface; DCAF15 is salmon and RBM39 green. **f** Superposition of the crosslinked DCAF15-RBM39 model (salmon) on apo DCAF15 (grey), aligned on the DCAF15 core over 362 Cα atoms, with interface residues excluded from the alignment (r.m.s.d. 0.91 Å). Inset, close-up of the region indicated, with side chains shown for the labelled residues.

We next sought to determine the structure of the DCAF15-RBM39 complex in the absence of a molecular glue. The reported affinity of RBM39 for DCAF15 is in the low micromolar range, RBM39(150-331) binding DDB1(ΔBPB)-DDA1-DCAF15Δpro with a K_d_ of 4.6 μM by biolayer interferometry and 6.4 μM by isothermal titration calorimetry^11^. Initial attempts to populate the complex by incubating CRL4^DCAF15^ with a tenfold molar excess of RBM39(241-327) yielded a reconstruction at 3.32 Å from 44,049 particles (Fig. 1c, Supplementary Fig. 2). Although density for the RBM39 helix occupying the DCAF15 substrate-binding groove was continuous, the remainder of the RNA-recognition motif 2 (RRM2) domain was poorly resolved. RBM39 exhibited an average density of 0.29 relative to DCAF15, with only 48% of its residues achieving a map-model correlation of at least 0.5. Interface residues were better resolved than the remainder of the domain, exhibiting 1.24-fold greater relative density. These observations indicate limited structural occupancy and/or conformational heterogeneity of RBM39 under the conditions used.

To improve the resolution of the complex, we introduced bis(sulfosuccinimidyl) suberate (BS3) crosslinks before vitrification. This yielded a reconstruction at 3.08 Å overall resolution, with local resolution of approximately 3.5 Å across the DCAF15-RBM39 interface (Fig. 1d, Supplementary Figs. 3 and 4). RBM39 density improved throughout the domain, with relative density increasing from 0.29 to 0.57 and the fraction of residues with a map-model correlation of at least 0.5 increasing from 48% to 85%. Importantly, the relative density of interface residues compared with the remainder of RBM39 remained similar before and after crosslinking (1.24 and 1.27, respectively). The same alpha helical features and placement were present in both the non-crosslinked and the crosslinked maps, consistent with preservation of the overall binding mode at the resolution achieved.

In the crosslinked reconstruction, RBM39 engages DCAF15 through residues 260-273 and 310-317, contacting 16 residues distributed across the Y139, R178, 226-233 and 545-574 regions of DCAF15 (Fig. 1e). The interface buries 829 Å^2^ of solvent-accessible surface area on each protein, accounting for 17% of the modelled RBM39(RRM2) surface (FreeSASA^16^, 1.4 Å probe), a lower bound given that side chains are incompletely modelled at ten interface positions. It is mediated by hydrophobic contacts, electrostatic interactions and several hydrogen bonds, including salt bridges between R178-E271 and R574-D264. Neither DDB1 nor DDA1 buries any surface at the RBM39 interface, indicating that substrate recognition is mediated directly by DCAF15.

We next compared apo and RBM39-bound DCAF15 to determine whether substrate engagement requires rearrangement of the receptor surface. Superposition using the DCAF15 core, excluding interface residues from the alignment, gave an r.m.s.d. of 0.91 Å over the 362 aligned Cα atoms, decreasing to 0.72 Å when poorly ordered loops adjacent to chain breaks were excluded. Across the 16 interface residues, the mean Cα deviation was 0.41 Å, with a maximum of 0.83 Å (Fig. 1f). Thus, the DCAF15 substrate-binding surface is substantially pre-organised in the absence of RBM39, with no substantial backbone rearrangement detected at the interface upon complex formation.

### Molecular dynamics analysis of DDB1(ΔBPB)-DDA1-DCAF15-RBM39

The model of the DDB1(ΔBPB)-DDA1-DCAF15-RBM39 complex obtained by cryo-EM was prepared and simulated in four independent 200 ns replicas, generating a conformational ensemble for pocket detection (Fig. 2a). Heavy-atom r.m.s.d. from the starting model rose over the first 20 ns of each 200 ns replica and drifted slowly thereafter (Supplementary Fig. 5a). Averaged over the remaining 180 ns, it was lowest for DDB1 (2.4-3.3 Å) and highest for DCAF15 and RBM39, both individually (4.3-5.4 Å and 3.3-4.3 Å) and as a pair (4.2-5.7 Å); the complex averaged 3.5-4.3 Å. The radius of gyration was unchanged over the same interval in all four replicas (Supplementary Fig. 5b), consistent with conformational rearrangement without substantial global expansion. The complex did not dissociate in any replica, burying 1,256-1,594 Å^2^ per protein at the DCAF15-RBM39 interface (Shrake-Rupley, 1.4 Å probe; Supplementary Fig. 5c). These areas exceed the 829 Å^2^ measured on the reconstruction as the BSA was computed over the full atom structures. Principal component analysis over the DCAF15-RBM39 heavy atoms showed all four trajectories sampling closely related conformations. One replica separates along the first component, driven by movements in DCAF15 loops (Supplementary Fig. 5d).

**Figure 2.**
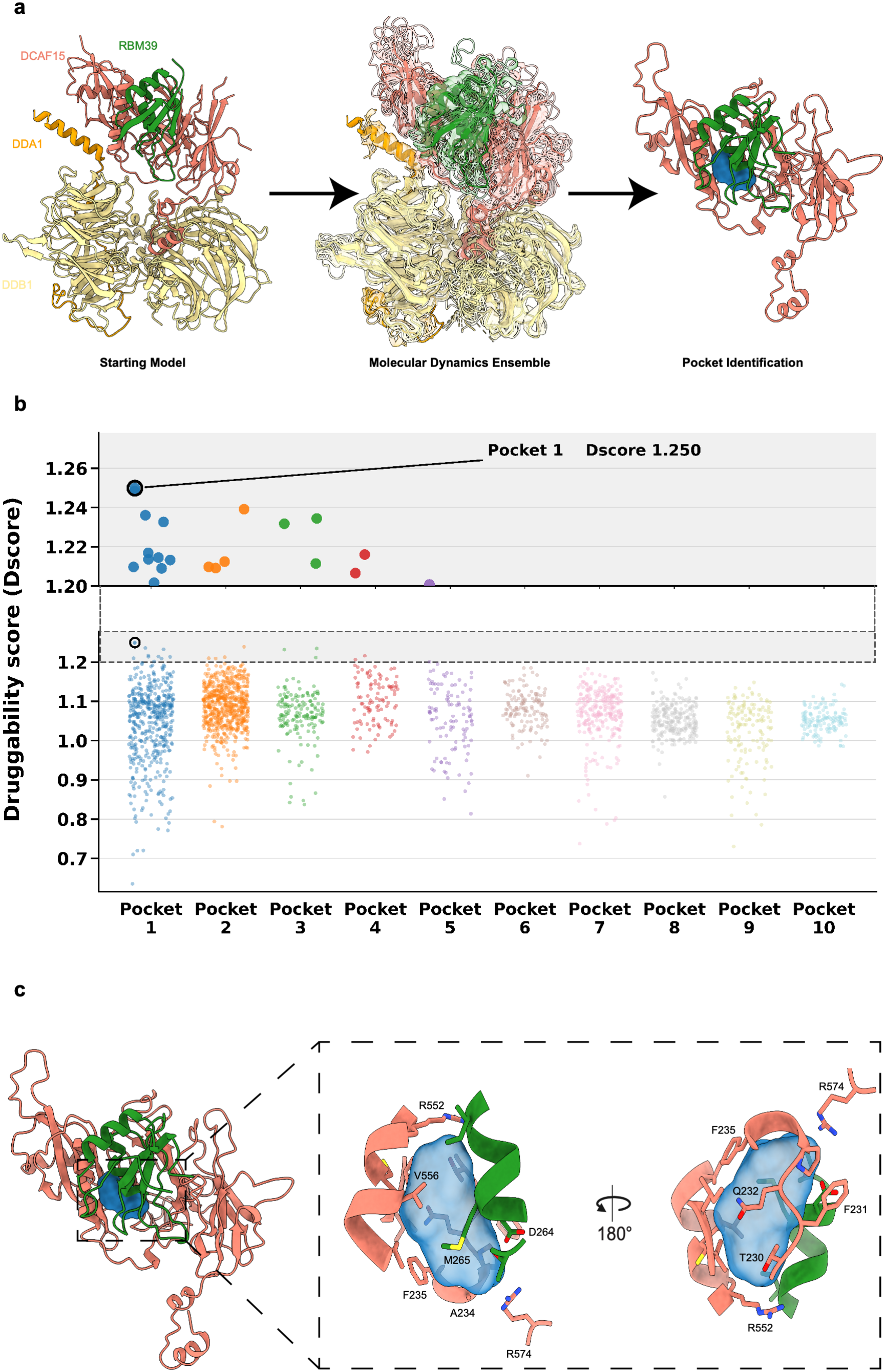
Identification of druggable pockets at the DCAF15-RBM39 interface from a molecular dynamics ensemble. **a** Workflow. Left, the prepared DDB1(ΔBPB)-DDA1-DCAF15-RBM39 model from cryo-EM single-particle analysis, coloured by subunit: DCAF15 salmon, DDB1 yellow, DDA1 orange, RBM39 green. Centre, the generation of conformational diversity of the complex, illustrated by randomly sampled frames from the molecular dynamics simulations, superposed on the highlighted starting model. Right, the DCAF15-RBM39 module carrying the top-ranked pocket drawn as a blue surface in the groove between the two chains. **b** Druggability score distribution of SiteMap detections belonging to the reported pockets, one point per detection, coloured by pocket. The upper panel expands the region at or above Dscore 1.20. The circled point is the highest-scoring interfacial detection in the whole ensemble (Pocket 1, Dscore 1.25, replica 4, frame 587), the frame used as the Pocket 1 docking receptor. **c** Pocket 1 representation. Left, the DCAF15-RBM39 module with the SiteMap identified pocket as a blue surface. Right, the boxed region in two views related by a 180° rotation, with the pocket as a blue surface and selected lining residues as stick representation; DCAF15 salmon, RBM39 green. Labelled are DCAF15 T230, F231, Q232, A234, F235, R552, V556 and R574, and RBM39 D264 and M265.

### Selection and virtual screening of a druggable pocket at the DCAF15-RBM39 interface

SiteMap^17^ returned 50,240 detections across the four trajectories (Supplementary Fig. 6a), 17,295 of them at the DCAF15-RBM39 interface (Supplementary Fig 6b). Ten pockets remained after filtering for druggability score, size and occupancy (Supplementary Fig. 6c)^18^. Pocket 1 had the globally highest Dscore (1.25) and a site volume of 224 Å^3^ (Fig. 2b). Over the molecular dynamics ensemble, the cluster containing Pocket 1 opened in 11.7% of frames at a mean druggability score of 1.04 and a mean volume of 338 Å^3^, with detections in three of the four replicas (Supplementary Fig. 6d). The molecular dynamics frame containing it (replica 4, frame 587) was taken forward as the receptor for virtual screening. The pocket is lined by DCAF15 T230 through F235, V477, I478, R552, C555, V556, V559 and R574, with RBM39 T262, D264, M265, G268 and I269 reaching across the interface (Fig. 2c).

Glide^19^ docking of the prepared Enamine Screening Collection (2025) produced 11,502,104 poses. After filtering on docking score and drug-likeness, collapsing each compound to its best-scoring pose, and applying ligand-efficiency, scaffold-size and scaffold-cluster cutoffs, 756,941 compounds remained (Fig. 3a, Supplementary Fig. 7a). Three rounds of molecular mechanics generalised Born surface area (MM-GBSA) rescored 11,722 compounds from this pool, concentrating sampling on the clusters producing low-strain, favourably scoring poses (Supplementary Fig. 7b). The 1,993 that passed both the strain and binding-energy criteria (Fig. 3b) were expanded to their chemotype sub-clusters, giving a final library of 126,431 compounds and 5,706 scaffold-cluster medoids for visual inspection (Fig. 3a). The 150 compounds selected for purchase span a broad region of the screening pool’s chemotype space (Fig. 3c) and have similar physicochemical property distributions (Supplementary Fig. 7c).

**Figure 3.**
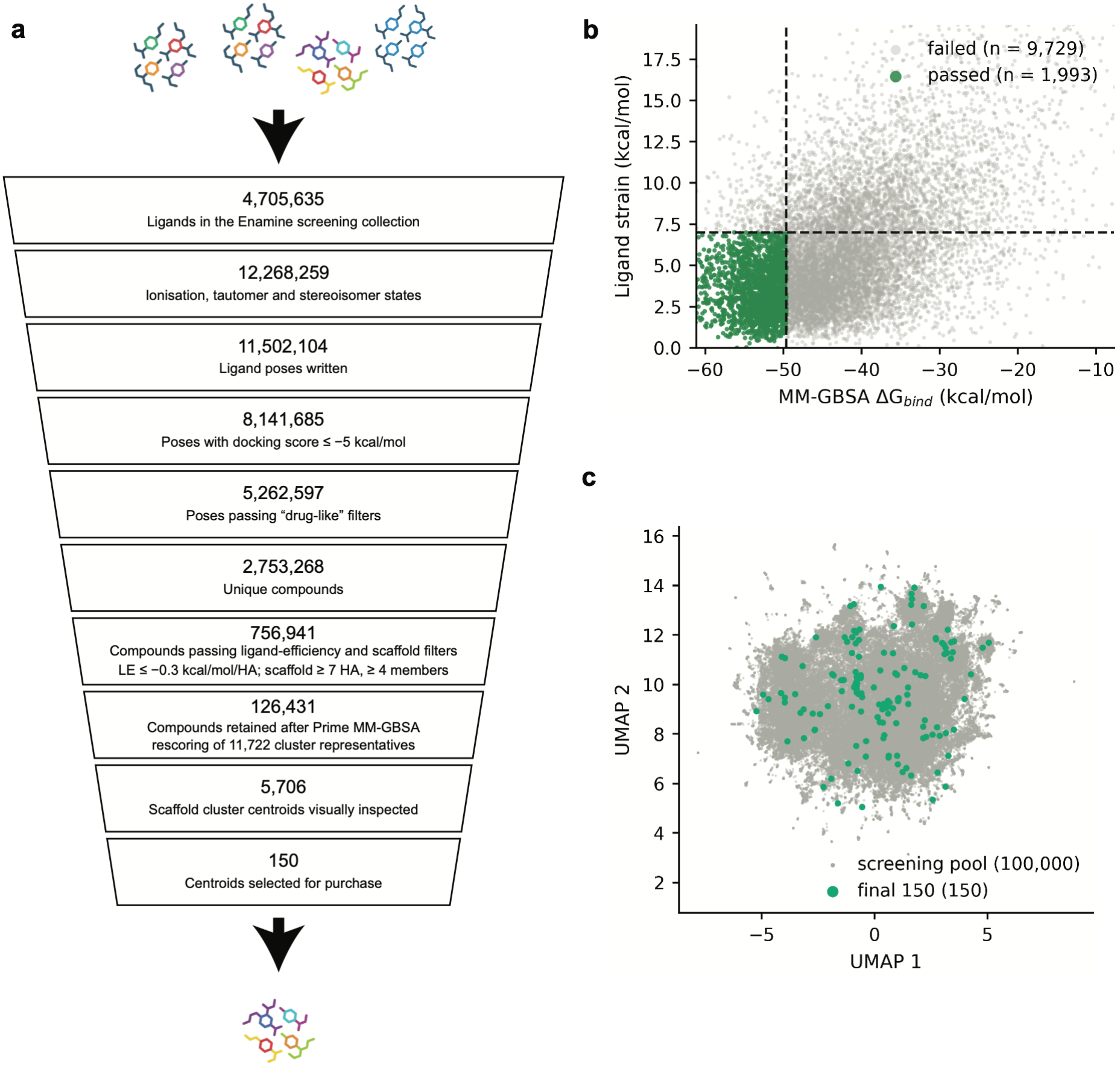
Virtual screening funnel for Pocket 1. **a** Attrition of the Enamine Screening Collection through the Pocket 1 workflow, read top to bottom, each block giving the number of entities generated/surviving the step named within it. **b** MM-GBSA internal ligand strain against MM-GBSA ΔG*bind* for the 11,722 compounds rescored over the three rounds. Dashed lines mark the two hit criteria, ligand strain at or below 7 kcal/mol and a binding energy at or below −49.6 kcal/mol, the lowest quartile of the low-strain set. Green, the 1,993 compounds meeting both criteria; grey, the 9,729 that do not. **c** UMAP embedding of ECFP4 fingerprints (Morgan, radius 2, 2,048 bits; Jaccard metric). A random sample of 100,000 compounds from the 756,941-compound screening pool (grey) and the 150 compounds selected for purchase (green) were embedded together in a single fit. LE: ligand efficiency; HA: heavy atoms; members: compounds sharing the same generic Bemis-Murcko scaffold.

### Glue-dependent RBM39 recruitment

We established a TR-FRET assay to measure compound-dependent recruitment of RBM39 to the DDB1(ΔBPB)-DDA1-DCAF15 subcomplex, which lacks the CUL4-binding BPB domain of DDB1 (Fig. 4a). The established molecular glue, indisulam, produced a robust concentration-dependent response, with an assay window of approximately 10-fold over background. Across six independent experiments, indisulam exhibited an EC_50_ of 1.31 μM (Fig. 4e). The assay demonstrated good reproducibility (DMSO coefficient of variation 1.0-3.2% across experiments).

**Figure 4.**
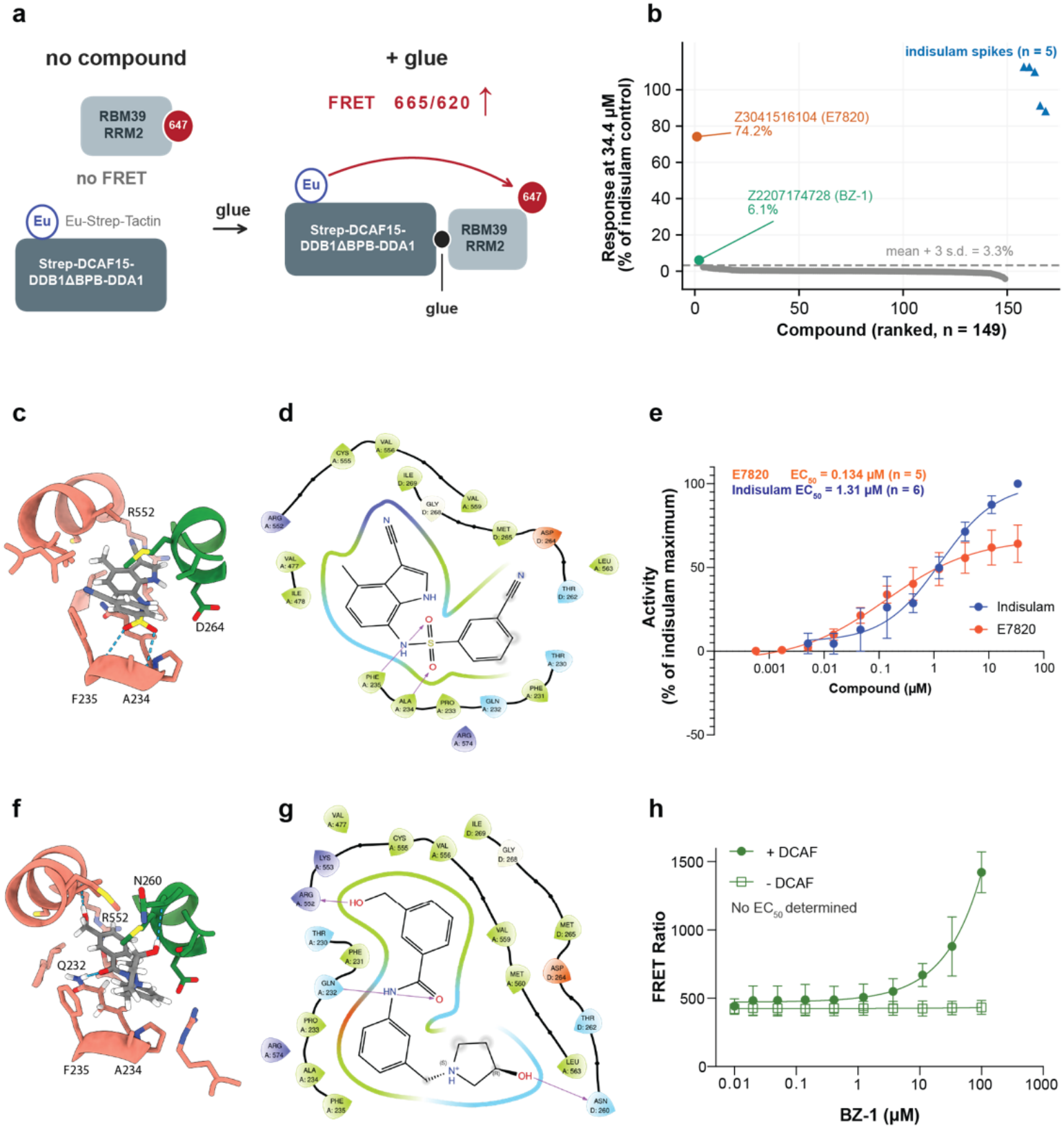
A pocket-directed screen recovers E7820 and identifies a chemically distinct candidate recruiter. **a** Principle of the TR-FRET recruitment assay: Strep-tagged DDB1(ΔBPB)-DDA1-DCAF15 is labelled through Eu-Strep-Tactin and RBM39 RRM2 carries an AlexaFluor 647 acceptor, so that compound-promoted association raises the 665/620 emission ratio. **b** Responses of 149 compounds at 34.4 μM in 1536-well format, each in duplicate wells, ranked and expressed as a percentage of the indisulam control blocks on the same plate. Blue, indisulam spiked into the compound field as an in-line positive control, separate from those blocks (n = 5). Dashed line, mean + 3 s.d. of the 148 compounds remaining after exclusion of E7820 (3.3%). **c, d** Predicted binding pose of E7820 in the interface cavity, with DCAF15 in salmon and RBM39 in green (c), and as a two-dimensional interaction diagram (d); poses from molecular docking. **e** Dose-response for E7820 (orange, n = 5) and indisulam (blue, n = 6). Points are means of independent experiments, error bars s.d. between experiments. **f, g** As c, d, for BZ-1. **h** Titration of BZ-1 up to 100 μM in the presence and absence of the Strep-tagged DDB1(ΔBPB)-DDA1-DCAF15 subcomplex, with Eu-Strep-Tactin and RBM39(241-327)-AlexaFluor 647 present at their usual concentrations in both conditions. Points are means of n = 3 independent experiments, error bars s.d. between experiments. The signal requires DCAF15 throughout the titration.

From the 150 compounds identified in the virtual screen, 149 were available to purchase from Enamine and were tested in the TR-FRET assay. The response for each compound was normalised to the indisulam controls on the same plate (Fig. 4b). One compound, Z3041516104, was clearly active, producing 74.2% of the indisulam response at the 34.4 μM ranking concentration. Across the other 148 compounds the mean response was 0.0 ± 1.1%; two exceeded the 3.3% hit threshold, and the stronger of these, Z2207174728, was taken forward.

Z3041516104 was identified as E7820, an established DCAF15 molecular glue (Fig. 4c, d). E7820 exhibited an EC_50_ of 0.134 μM across five independent experiments (Fig. 4e), approximately ten-fold more potent than indisulam. However, its fitted maximal recruitment response reached only 66 ± 10% of the indisulam maximum, indicating a difference in potency and maximal assay response; the 74.2% quoted above is a single-concentration screen value. The screen therefore recovered an established molecular glue from a chemically diverse library using a pocket identified in simulations of the experimentally determined compound-free complex.

The second hit, Z2207174728 (BZ-1), is a benzamide chemically distinct from the established aryl sulfonamide molecular glues (Fig. 4f, g). BZ-1 produced a reproducible TR-FRET response across three independent experiments, reaching 22.7 ± 6.1% of the indisulam maximum at 200 μM, the highest concentration tested (Supplementary Fig. 8a). The response required DCAF15 and was competed by unlabelled RBM39-RRM2 (Fig. 4h, Supplementary Fig. 8b). However, no plateau was reached within the tested concentration range, preventing determination of an EC_50_. This modest response identifies BZ-1 as a chemically distinct candidate for further validation of recruitment and binding at the DCAF15-RBM39 interface.

### Molecular dynamics of the BZ-1 complex

To test whether the predicted binding mode of BZ-1 survives unrestrained dynamics, its docked complex with Pocket 1 was carried into six independent 200 ns simulations differing only in their initial velocities. The ligand remained in the pocket in all six (Supplementary Fig. 9b), with the pose held in part by hydrogen bonds to DCAF15 Q232 and RBM39 D264 and by a water bridge to DCAF15 T230 (Supplementary Fig. 9a, c). These simulations support the stability of the proposed pose on the sampled timescale, with alternative anchoring interactions, but do not establish the binding site experimentally.

### Comparison with known DCAF15-RBM39 degraders

Pocket 1, the globally highest ranked pocket in the ensemble, coincides with the binding site of the aryl-sulfonamide degraders. Its lining includes the backbone amides of DCAF15 A234 and F235, which lie 3.0 and 3.4 Å from the nearest site points and donate the two hydrogen bonds accepted by the sulfonyl oxygens of aryl-sulfonamides in the glue-bound structures^11,14,15^. We examined five published DCAF15-RBM39 glues present in the screening collection: E7820 (Z3041516104)^11,14^, indisulam (Z2724205552)^15^, tasisulam (Z442229142)^12^, chloroquinoxaline sulfonamide (Z2736151234)^12^ and dCeMM1 (Z49616871)^20^. All five docked into Pocket 1 with poses compatible with the known aryl-sulfonamide binding mode. This comparison indicates that the simulated compound-free ensemble contains a pocket conformation compatible with binding of established glues.

Docking scores for the five ranged from −7.61 to −6.86 kcal/mol, against a library median of −6.49 kcal/mol, placing them in the top 8-33% of compounds. Tasisulam and dCeMM1 were removed during library filtering by the drug-likeness panel, each on calculated LogP alone (4.19 and 4.10, ceiling 4). Chloroquinoxaline sulfonamide satisfied all property criteria but was removed when its chemotype cluster was rescored by MM-GBSA and yielded no hit. E7820 and indisulam both reached the final library having the same generic Bemis-Murcko scaffold. The attrition of the known glues therefore followed from the use of filtering criteria adapted from conventional drug-like and lead-like compound selection, which limited how many reached the final purchase list. The generality of these criteria for molecular glues remains uncertain^7^. Which properties should define a glue-oriented screening library, and whether such rules would generalise across ligase-substrate pairs, remain an active area of research^21-23^.

## Discussion

Molecular glue degraders act by creating or strengthening an interaction between a target and an E3 ligase. Where a glue strengthens a pre-existing interaction, the unliganded complex may act as a starting point for discovery^5^. To do that, a ligandable pocket must be identified within a weak, conformationally heterogeneous complex whose structure is difficult to determine. Here we determined structures of apo CRL4^DCAF15^ and of its unliganded complex with RBM39, using mild chemical crosslinking to resolve a weakly associated assembly, identified a ligandable cavity at the interface, and screened that cavity prospectively. Testing 149 compounds identified E7820, an established aryl sulfonamide that acts at this site, and BZ-1, a weak candidate recruiter from an unrelated chemotype.

Our structures provide direct evidence for an association between DCAF15 and RBM39 in the absence of compound. The affinity of this interaction has been reported in the low micromolar range^11^, and a 1:1 complex has been observed directly by native mass spectrometry as a minor species in the absence of compound^24^. Other studies have been unable to detect binary binding at all, by TR-FRET at concentrations up to 10 μM^14^, or by analytical ultracentrifugation up to 80 μM^15^. We show that the two proteins associate without a molecular glue, engaging the same DCAF15 surface - including the R178-E271 and R574-D264 salt bridges - as in the sulfonamide-bound ternary complexes^14,15^. Mild chemical crosslinking improved map resolution while preserving the overall binding mode within the resolution of the maps. Similar helical placement and interface-to-domain density ratios were observed with and without crosslinker. The approach may be applicable to other associations too weak or too heterogeneous for structure determination by conventional means. Weak protein-protein interfaces can sample multiple conformations. Therefore, simulating the unliganded complex and detecting pockets across the resulting ensemble provides a way to identify transient pockets that may not be apparent in a single static structure.

Three of the five published degraders examined did not reach the purchase list, two of them removed on calculated LogP alone. The criteria responsible were those in routine use in computational chemistry, and their suitability for molecular glues is not established: the small-molecule attributes associated with drug-induced proximity, and the protein pairs amenable to it, have been described as poorly articulated^7^, and in silico design methods for this compound class remain under development^22^. Filters of this kind can therefore discard known actives. Where the relevant chemotype is not known in advance, the stringency applied is best treated as a trade-off between the number of compounds that can be carried forward and the risk of removing them, rather than as a fixed standard.

The workflow used an experimentally determined compound-free complex as the starting point for pocket detection and screening, although an existing crystal structure was used as the initial model during model building. Recovery of E7820 shows that screening against the resulting pocket can identify an established molecular glue from a chemically diverse library. This provides a proof of concept in a system with known glue chemistry; establishing broader predictive performance will require prospective evaluation across additional protein pairs.

BZ-1 is a benzamide, structurally unrelated to the aryl sulfonamides, and produces a reproducible, concentration-dependent TR-FRET response consistent with RBM39 recruitment to DCAF15. The response is weak. No plateau was reached up to 200 μM, the highest concentration tested, so no EC_50_ can be reported, and its highest observed response is a small fraction of that of indisulam. We therefore present BZ-1 as a candidate recruitment hit requiring further validation. Its binding site, scope for chemical optimisation and ability to support RBM39 degradation in cells remain to be determined.

Few of the several hundred human E3 ligases have been used for targeted degradation^3^, and the pairs that can be glued remain largely unmapped. The present work suggests one way of narrowing that space: where a ligase and a substrate associate weakly in the absence of compound, the structure of that interaction can be probed for ligandable pockets before compound screening, and identification of a plausible interfacial pocket can help prioritise the pair for further investigation.

## Methods

### Cloning, protein expression and purification

#### CRL4^DCAF15^ complex (CUL4B-RBX1-DDB1-DDA1-DCAF15)

Full-length DCAF15 and full-length DDA1 were cloned into the baculovirus transfer vector pFBDM. CUL4B bearing an N-terminal Twin-Strep tag, RBX1 and full-length DDB1 were cloned into a second pFBDM vector. Bacmids were generated in DH10Bac cells and baculoviruses were produced and amplified in Sf9 cells. The five subunits were co-expressed in High Five cells by co-infection with respective viruses, and cultures were grown with agitation at 28 °C for 72 h.

All subsequent steps were performed at 4 °C. Cell pellets were resuspended in lysis buffer (50 mM Tris-HCl pH 8, 250 mM NaCl, 5 mM EDTA, 1 mM TCEP) supplemented with benzamidine, cOmplete protease inhibitor tablets (Roche), pepstatin and Pierce Universal Nuclease (Thermo Fisher Scientific). Cells were lysed by sonication, and the clarified lysate was incubated with Strep-Tactin resin (IBA Lifesciences), pre-equilibrated in lysis buffer. Bound protein was eluted with 2.5 mM desthiobiotin, concentrated and further purified on a Superdex200 Increase 10/300 GL column (Cytiva) equilibrated in lysis buffer. Fractions containing the intact complex were pooled and concentrated using a 100 kDa molecular weight cut-off concentrator.

#### DDB1(ΔBPB)-DDA1-DCAF15 subcomplex

DDB1(ΔBPB), comprising DDB1 residues 1-395, 706-1140 joined by a GGNGNSG linker in place of the BPB domain, was cloned into pFBDM. Full-length DCAF15 bearing an N-terminal Twin-Strep tag and full-length DDA1 were cloned into separate pFBDM vectors. The three subunits were co-expressed in High Five cells by co-infection with the respective viruses (4%:4%:2% by volume for DDB1(ΔBPB):DDA1:DCAF15), and cultures were grown with agitation at 28 °C for 72 h.

Cell pellets were resuspended in lysis buffer (50 mM Tris-HCl pH 8, 500 mM NaCl, 10% (v/v) glycerol, 2 mM TCEP) supplemented with cOmplete protease inhibitor tablets and nuclease. Cells were lysed by sonication, and the clarified lysate was applied to a Strep-Tactin Superflow Plus Cartridge (Qiagen), pre-equilibrated with lysis buffer. Protein was eluted with 2.5 mM desthiobiotin, concentrated, and further purified on a HiLoad Superdex200 16/600 column (Cytiva) in 50 mM HEPES-NaOH pH 8, 150 mM NaCl, 1 mM TCEP. Fractions containing the complex were pooled and concentrated using a 30 kDa molecular weight cut-off concentrator.

#### RBM39 constructs

RBM39 residues 241-327 were cloned into pGEX6P1 with an N-terminal GST tag in two forms: one without a C-terminal tag and one with a C-terminal 3xFLAG tag. Proteins were expressed in *E. coli* BL21 (DE3) cells (18 °C overnight by induction with 0.5 mM IPTG). Cell pellets were resuspended in lysis buffer (50 mM HEPES-NaOH pH 8, 300 mM NaCl, 5 mM EDTA, 5% (v/v) glycerol, 1 mM TCEP) supplemented with lysozyme, protease inhibitor tablets and nuclease. Cells were lysed by sonication, and the clarified lysate was incubated with Glutathione Sepharose 4B resin (Cytiva) for 1-2 h. The resin was washed sequentially with lysis buffer, high-salt wash buffer (lysis buffer containing 1 M NaCl) and lysis buffer, then incubated with 3C protease overnight to release the GST-cleaved protein. Cleaved protein was collected in the flow-through and further purified on a HiLoad Superdex75 16/600 column (Cytiva) in 50 mM HEPES-NaOH pH 8, 150 mM NaCl, 1 mM TCEP. Protein was concentrated using a 3 kDa molecular weight cut-off concentrator. The untagged protein was used for cryo-EM. For TR-FRET, the C-terminally 3xFLAG-tagged protein was labelled with AlexaFluor 647 C2-maleimide (Thermo Fisher Scientific) and separated from unreacted dye by size-exclusion chromatography; the degree of labelling was approximately 90% by intact mass spectrometry.

#### Cryo-EM sample preparation and data acquisition

Three samples were prepared. For the apo sample, CRL4^DCAF15^ complex at 5 μM was applied directly to grids. For the mass-action sample, 5 μM CRL4^DCAF15^ was incubated with 50 μM RBM39(241-327) for 30 min on ice before application to grids. For the crosslinked sample, 10 μM CRL4^DCAF15^ and 100 μM RBM39(241-327) in 20 mM HEPES-NaOH pH 8.0, 150 mM NaCl, 1 mM TCEP were incubated for 1 h on ice then crosslinked by addition of BS3 (Thermo Fisher Scientific, A39266) to 2.5 mM final and incubated for 1 h on ice. Reactions were quenched with 50 mM Tris-HCl pH 8 for 20 min on ice, and crosslinked samples were diluted to 5 μM in the same buffer immediately before grid preparation.

4 μL of sample was applied to 300-mesh Au-Flat R1.2/1.3 grids (Electron Microscopy Sciences) that had been glow-discharged for 60 s at 30 mA, and plunge-frozen in liquid ethane using either a Vitrobot Mark IV (Thermo Fisher Scientific) or a Leica EM GP2 (Leica Microsystems), in both cases at 4 °C and 100% humidity. Blot time of 7 s was used on the Vitrobot and 3 s on the Leica.

Data were collected on a Titan Krios electron microscope (Thermo Fisher Scientific) operating at 300 kV, equipped with a Falcon 4i detector. Movies were acquired automatically using EPU (Thermo Fisher Scientific) at a calibrated pixel size of 0.95 Å. Collection details are summarised in Table 1.

#### Cryo-EM image processing

Movies were motion-corrected and dose-weighted, contrast transfer function parameters were estimated, and particles were picked and extracted in RELION (v5.0)^25^. Extracted particles were imported into CryoSPARC (v4.5.1)^26^ for all subsequent steps. Complete processing trees, with the particle numbers retained at each stage, are given in Supplementary Figs. 1-3.

For the apo dataset, 322,050 particles gave a final map at 2.96 Å. For the crosslinked dataset, 3D classification into ten classes isolated 89,007 particles with well-ordered density for RBM39, which refined to 3.08 Å. For the mass-action dataset, 44,049 particles gave a map at 3.32 Å. All reconstructions used a 400-pixel box at 0.95 Å per pixel, and resolutions are reported at the gold-standard FSC = 0.143 criterion using an auto-tightened mask with phase-randomisation correction. Final maps were sharpened in CryoSPARC, and DeepEMhancer^27^-sharpened maps were used for figures.

#### Model building

For apo CRL4^DCAF15^, PDB 6UE5 (ref. 15) was placed into the map in ChimeraX^28^, followed by visual inspection of the residues in Coot (v1.1.19)^29^. For the crosslinked CRL4^DCAF15^-RBM39, the apo model was used as the starting model. For density corresponding to RBM39, PDB 7Q33 (ref. 30; chain A), with the bound RNA removed, was used as a starting model and residues not included in this construct or represented by the density were deleted. Both structures were refined with rounds of model building in Coot and real-space refinement with PHENIX (v1.21)^31,32^. Validation was performed in PHENIX using MolProbity^33^. Figures were generated in ChimeraX (v1.11).

### TR-FRET recruitment assays

#### Assay conditions

Assays were performed in 25 mM HEPES-NaOH pH 7.4, 100 mM NaCl, 0.1 mg ml^−1^ BSA, 0.005% (v/v) Tween-20 and 0.5 mM TCEP. The DDB1(ΔBPB)-DDA1-DCAF15 complex and AlexaFluor 647-labelled RBM39(241-327) were combined at twice their final concentrations with compound, dispensed acoustically from DMSO stocks (Echo 555, Labcyte) with DMSO backfill to 1% final, except the BZ-1 titration, which was backfilled to 2% throughout because 200 μM could not be reached at 1% from the available stock, and incubated for 1 h on ice. An equal volume of Eu-Strep-Tactin (Revvity 610STKLB) was then added, giving final concentrations of 10 nM DCAF15 complex, 100 nM labelled RBM39 and 1.5 nM Eu-Strep-Tactin. Dose-response experiments were performed in 20 μL in white low-volume 384-well plates; the compound screen was performed in 8 μL in white 1536-well plates (Greiner 782900). After a further 1 h at room temperature, plates were read on a PHERAstar FSX (BMG Labtech) using the HTRF 337/665/620 module (integration start 50 μs, integration time 400 μs, 200 flashes per well for 384- and 1536-well plates). The TR-FRET ratio is the 665/620 emission ratio × 10^4^. The assay baseline was unchanged between 0.1% and 3% DMSO, while the indisulam assay window at 2% was 89% of its value at 1%; BZ-1 responses, which are normalised to an indisulam reference measured at 1%, are therefore conservative by approximately one tenth.

#### Compound screen

The 149 compounds obtained were screened in duplicate as a ten-point dose-response from 100 μM in approximately three-fold dilutions, distributed across three 1536-well plates with three or four concentrations per plate arranged as quadrant blocks. Each plate carried 64 wells of indisulam and 64 wells of DMSO as whole blocks in columns 23-26, mirrored between the upper and lower halves so that a vertical gradient would be detected; none was observed (upper- versus lower-half DMSO medians differed by 0.1-1.0%). Indisulam was additionally spiked into the compound field at five positions on each plate, so that every screening concentration carried five spiked replicates in duplicate wells; these are plotted in Fig. 4b as an in-line positive control and were not used for normalisation or for the assay-quality statistics below. Responses are expressed as a percentage of the indisulam control blocks on the same plate after subtraction of the DMSO mean. Assay quality per plate: signal-to-background 10.3, 11.5 and 11.0; Z′ 0.62, 0.87 and 0.76; DMSO coefficient of variation 1.0-1.5%. Ranking and Fig. 4b use the 34.4 μM responses; at 100 μM compound-intrinsic absorbance suppresses both emission channels and inflates the apparent response of inactive compounds (Supplementary Fig. 10). Compounds were called active where the response exceeded the mean plus three standard deviations of the library, equivalent to 3.3% of the indisulam control. E7820 was excluded from that population as a single large outlier, leaving 148 compounds; retaining it raises the standard deviation from 1.1% to 6.2% and the threshold to 19%.

#### Dose-response analysis

Dose-response experiments were performed on separate days with two or three technical replicates per concentration. Indisulam, E7820 were titrated from 100 μM in three-fold dilutions over ten points to 5.1 nM. BZ-1 was titrated from 100 μM over ten points to 10 nM. EC_50_ values were calculated by using agonist versus response variable slope (four parameter model) in GraphPad Prism (v11.2.0). The top of the indisulam fit was constrained to 100%, defining the normalisation reference; all other fits were unconstrained. At 100 μM indisulam and E7820 suppress both emission channels and inflate the ratio, whereas BZ-1 does not (Supplementary Fig. 10). BZ-1 did not reach a plateau within the tested range and no EC_50_ is reported. Screen data were processed in Python 3.13 (NumPy 2.5, SciPy 1.18) and figures were drawn with Matplotlib 3.11.

### Structure preparation and molecular dynamics

The DDB1(ΔBPB)-DDA1-DCAF15-RBM39 model obtained from cryo-EM single-particle analysis was prepared with the Protein Preparation Wizard^34^: chain termini were capped, loops shorter than 20 residues were rebuilt with Prime^35,36^ from the construct sequence, protonation states were assigned with PROPKA^37^ at pH 7.4, and the structure was minimised with the OPLS4 force field^38^ under a 0.3 Å heavy-atom restraint. The complex was solvated in TIP3P water in an orthorhombic box with a 15 Å buffer, neutralised and brought to 0.15 M NaCl, giving a system of 198,827 atoms. Four independent replicas were run in Desmond^39^ for 200 ns each in the NPT ensemble at 300 K and 1 bar, differing only in the seed used to initialise velocities, with coordinates written every 200 ps. Trajectories were analysed for heavy-atom r.m.s.d. by region, radius of gyration, buried surface area at the DCAF15-RBM39 interface, and principal components over the DCAF15-RBM39 heavy atoms.

### Pocket identification at the DCAF15-RBM39 interface

Every frame of the four trajectories was reduced to the DCAF15-RBM39 module and submitted to SiteMap^17,40^ via the trajectory_binding_site_volumes.py script. Detections lined by residues from both chains were reduced to binary residue fingerprints. Pairwise Dice similarities between the distinct fingerprints were converted to distances (1 − Dice) and clustered using agglomerative clustering on the computed matrix, using complete linkage and a distance threshold of 0.7, equivalent to a minimum Dice similarity of 0.3, each cluster defining one candidate pocket. A pocket was retained if its mean druggability score exceeded 1.0, its mean volume exceeded 150 Å^3^ and it was detected in at least 2% of frames^17,18^. Retained pockets were ranked by maximum druggability score.

### Preparation of ligand library for virtual screening

The input library was the Enamine Screening Collection (December 2025 release). The SDF file was prepared with LigPrep following these settings: MAX_ATOMS 500, FORCE_FIELD 16 (OPLS4/S-OPLS), EPIK yes, EPIKX no, EPIK_METAL_BINDING no, INCLUDE_ORIGINAL_STATE no, DETERMINE_CHIRALITIES no, IGNORE_CHIRALITIES no and NUM_STEREOISOMERS 32. Epik was run at pH 7.0 generating up to 8 tautomers per structure^41^. LigPrep wrote one entry per ionisation, tautomer and stereoisomer state.

### Docking-based virtual screening at the DCAF15-RBM39 interface

The representative frame was re-prepared and minimised under a 0.3 Å heavy-atom restraint, and a receptor grid was centred on the centroid of the SiteMap site points defining the pocket. The prepared library was docked with Glide^19^ in Standard Precision mode using the OPLS_2005 force field, with one pose written per state. Docked poses were filtered first on docking score, at or below −5 kcal/mol, and then on a panel of seven drug-likeness criteria: 12 or fewer hydrogen-bond acceptors, 5 or fewer donors, calculated LogP between −1 and 4, polar surface area between 50 and 130 Å^2^, molecular weight between 250 and 500 Da, 10 or fewer rotatable bonds, and 3 or fewer chiral centres^42,43^. A ligand-efficiency cutoff of −0.3 kcal/mol per heavy atom was then applied^44^, and each compound was collapsed to its single best-scoring state. The retained poses were converted to structural interaction fingerprints over the 488 receptor residues^45^, nine bits per residue, and clustered by greedy sphere exclusion at a Tanimoto threshold of 0.6, so that each cluster represents a distinct predicted binding mode. Compounds were additionally assigned to chemotype clusters by exact match of the generic, all-carbon Bemis-Murcko scaffold^46^. Compounds whose generic scaffold contained fewer than seven heavy atoms were removed, and scaffold clusters with three or fewer members were then discarded, giving the fixed pool of 756,941 compounds used in rescoring rounds.

### MM-GBSA rescoring of docked library

Prime MM-GBSA with the VSGB 2.0 solvation model^47^ and a rigid receptor was used to rescore docked poses over three rounds. Round 1 scored 1,000 compounds drawn from the pool by stratified sampling across interaction-fingerprint clusters in proportion to cluster size, with a minimum of one compound per cluster at a fixed random seed. For rounds 2 and 3, a tested compound was kept if its ligand strain was at or below 7 kcal/mol and its binding energy at or below the running median of all compounds tested so far. Clusters containing at least one kept compound, and from round 3 at least 50 pool members, were sub-clustered on ECFP4 fingerprints (Morgan, radius 2, 2,048 bits)^48^ with BitBirch^49^ under the diameter merge criterion and a branching factor of 1,024, at a distance threshold of 0.165 in round 2 and 0.20 in round 3. The medoid of every sub-cluster containing no previously scored compound was submitted for rescoring, subject to a minimum of three members in round 3. The final library was assembled under a stricter criterion: ligand strain at or below 7 kcal/mol and a binding energy in the lowest quartile of the low-strain tested set. Interaction-fingerprint clusters with at least one hit and at least 50 members were sub-clustered at 0.20, and every member of any sub-cluster with at least three members and at least one hit was retained. Scaffold clusters with fewer than three members were removed, as were scaffold clusters that had been sampled without yielding a hit; unsampled scaffold clusters were kept. One medoid per remaining scaffold cluster was carried to visual inspection.

### Visual inspection and purchase

The medoids entering inspection were rescored independently by torsional-strain rescoring, then inspected in Maestro alongside their binding energies, strain energies and docking scores, from which 150 compounds were selected for purchase.

### Molecular dynamics of BZ-1

The docked complex of BZ-1 in Pocket 1 was prepared with the System Builder, solvated in an orthorhombic box of TIP3P water, neutralised with Na^+^ and Cl^−^ counterions and described with the OPLS4 force field. Each system was relaxed with the standard Desmond protocol. Six independent replicas were run, differing only in the random seed used to assign initial velocities. The trajectories were analysed with the Simulation Interactions Diagram in Maestro (Schrödinger Release 2025-1: Maestro, Schrödinger, LLC, New York, NY, 2026.) after concatenating all frames into one ensemble using the trj_merge.py script.

## Data availability

Cryo-EM maps and atomic models will be deposited in the Electron Microscopy Data Bank and the Protein Data Bank, and accession codes will be added to a revised version of this preprint. Maps, models and validation reports are available from the corresponding author on request.

## Acknowledgements

We thank members of the Enchev lab for their comments and suggestions throughout this work. We thank the Structural Biology STP at the Francis Crick Institute for access to and support with electron microscopy, and Andrea Nans for assistance with data collection. We thank the Scientific Computing STP for access to high-performance computing resources. We thank colleagues at AstraZeneca for discussion as part of the Prosperity Partnership.

## Author contributions

N.O.M. and A-N.P. contributed equally. N.O.M. designed and performed cloning, protein expression and purification, cryo-EM sample preparation, data collection, processing and model building. A-N.P. performed the molecular dynamics simulations, pocket analysis and virtual screening, and analysed the computational data. L.C. designed and supervised the computational workflow and contributed to pocket selection and compound prioritisation. J.H. and N.O.M. designed and developed the TR-FRET recruitment assay and performed the compound screen, with M.H. providing screening infrastructure and oversight. J.B.R.-M. performed initial cloning, protein expression and purification. R.I.E. conceived and supervised the study and acquired funding. N.O.M., A-N.P. and R.I.E. wrote the manuscript with input from all authors.

## Competing interests

The authors declare no competing interests.

## Funding

Research in the Enchev laboratory was supported by core funding to the Francis Crick Institute from Cancer Research UK (CC2059), the UK Medical Research Council (CC2059) and Wellcome (CC2059), and by the UKRI (EPSRC, BBSRC and MRC) Prosperity Partnership in collaboration with AstraZeneca (EP/X025357/1).

## Notes

### Competing Interest Statement

The authors have declared no competing interest.

## References

1. Shrivastav, P., Singh, R. & Wiemer, A. J. Molecular glues evolve from serendipity to rational design. Trends Pharmacol. Sci. 47, 85–99 (2026). 10.1016/j.tips.2025.10.013

2. Dewey, J. A. et al. Molecular glue discovery: current and future approaches. J. Med. Chem. 66, 9278–9296 (2023). 10.1021/acs.jmedchem.3c00449

3. Schapira, M., Calabrese, M. F., Bullock, A. N. & Crews, C. M. Targeted protein degradation: expanding the toolbox. Nat. Rev. Drug Discov. 18, 949–963 (2019). 10.1038/s41573-019-0047-y

4. Petzold, G., Fischer, E. S. & Thomä, N. H. Structural basis of lenalidomide-induced CK1α degradation by the CRL4-CRBN ubiquitin ligase. Nature 532, 127–130 (2016). 10.1038/nature16979

5. Soini, L., Leysen, S., Davis, J. & Ottmann, C. Molecular glues to stabilise protein-protein interactions. Curr. Opin. Chem. Biol. 69, 102169 (2022). 10.1016/j.cbpa.2022.102169

6. Atik, S. B. & Dickson, A. Assessing the stability of molecular glues with weighted ensemble simulations. J. Chem. Theory Comput. 22, 7801–7810 (2026). 10.1021/acs.jctc.6c00319

7. Lu, J. et al. Systematic molecular glue drug discovery with a high-throughput effector protein remodeling platform. Preprint at bioRxiv (2025). 10.1101/2025.07.17.664724

8. Simonetta, K. R. et al. Prospective discovery of small molecule enhancers of an E3 ligase-substrate interaction. Nat. Commun. 10, 1402 (2019). 10.1038/s41467-019-09358-9

9. Hanzl, A. et al. E3-specific degrader discovery by dynamic tracing of substrate receptor abundance. J. Am. Chem. Soc. 145, 1176–1184 (2023). 10.1021/jacs.2c10784

10. Skolnick, J., Srinivasan, B. & Zhou, H. GlueFinder: a data-driven framework for the rational discovery of molecular glues. J. Chem. Inf. Model. 66, 3368–3382 (2026). 10.1021/acs.jcim.5c03232

11. Du, X. et al. Structural basis and kinetic pathway of RBM39 recruitment to DCAF15 by a sulfonamide molecular glue E7820. Structure 27, 1625–1633 (2019). 10.1016/j.str.2019.10.005

12. Han, T. et al. Anticancer sulfonamides target splicing by inducing RBM39 degradation via recruitment to DCAF15. Science 356, eaal3755 (2017). 10.1126/science.aal3755

13. Uehara, T. et al. Selective degradation of splicing factor CAPERα by anticancer sulfonamides. Nat. Chem. Biol. 13, 675–680 (2017). 10.1038/nchembio.2363

14. Faust, T. B. et al. Structural complementarity facilitates E7820-mediated degradation of RBM39 by DCAF15. Nat. Chem. Biol. 16, 7–14 (2020). 10.1038/s41589-019-0378-3

15. Bussiere, D. E. et al. Structural basis of indisulam-mediated RBM39 recruitment to DCAF15 E3 ligase complex. Nat. Chem. Biol. 16, 15–23 (2020). 10.1038/s41589-019-0411-6

16. Mitternacht, S. FreeSASA: an open source C library for solvent accessible surface area calculations. F1000Res. 5, 189 (2016). 10.12688/f1000research.7931.1

17. Halgren, T. A. Identifying and characterizing binding sites and assessing druggability. J. Chem. Inf. Model. 49, 377–389 (2009). 10.1021/ci800324m

18. Loving, K. A., Lin, A. & Cheng, A. C. Structure-based druggability assessment of the mammalian structural proteome with inclusion of light protein flexibility. PLoS Comput. Biol. 10, e1003741 (2014). 10.1371/journal.pcbi.1003741

19. Friesner, R. A. et al. Glide: a new approach for rapid, accurate docking and scoring. 1. Method and assessment of docking accuracy. J. Med. Chem. 47, 1739–1749 (2004). 10.1021/jm0306430

20. Mayor-Ruiz, C. et al. Rational discovery of molecular glue degraders via scalable chemical profiling. Nat. Chem. Biol. 16, 1199–1207 (2020). 10.1038/s41589-020-0594-x

21. Ben Geoffrey, A. S., Agrawal, D., Kulkarni, N. M. & Gunasekaran, M. Molecular Glue-Design-Evaluator (MOLDE): an advanced method for in silico molecular glue design. ACS Omega 10, 6650–6662 (2025). 10.1021/acsomega.4c08049

22. Izaguirre, J. A. et al. Discovery of molecular glues by modeling ternary complex conformational ensembles and thermodynamic stability. Preprint at bioRxiv (2025). 10.1101/2025.01.13.632817

23. Rui, H. et al. Protein-protein interfaces in molecular glue-induced ternary complexes: classification, characterization, and prediction. RSC Chem. Biol. 4, 192–215 (2023). 10.1039/d2cb00207h

24. Jackson, C. & Beveridge, R. Native mass spectrometry of complexes formed by molecular glues reveals stoichiometric rearrangement of E3 ligases. Analyst 149, 3178–3185 (2024). 10.1039/d4an00110a

25. Kimanius, D. et al. Data-driven regularization lowers the size barrier of cryo-EM structure determination. Nat. Methods 21, 1216–1221 (2024). 10.1038/s41592-024-02304-8

26. Punjani, A., Rubinstein, J. L., Fleet, D. J. & Brubaker, M. A. cryoSPARC: algorithms for rapid unsupervised cryo-EM structure determination. Nat. Methods 14, 290–296 (2017). 10.1038/nmeth.4169

27. Sanchez-Garcia, R. et al. DeepEMhancer: a deep learning solution for cryo-EM volume post-processing. Commun. Biol. 4, 874 (2021). 10.1038/s42003-021-02399-1

28. Meng, E. C. et al. UCSF ChimeraX: tools for structure building and analysis. Protein Sci. 32, e4792 (2023). 10.1002/pro.4792

29. Casañal, A., Lohkamp, B. & Emsley, P. Current developments in Coot for macromolecular model building of electron cryo-microscopy and crystallographic data. Protein Sci. 29, 1069–1078 (2020). 10.1002/pro.3791

30. Campagne, S. et al. Molecular basis of RNA-binding and autoregulation by the cancer-associated splicing factor RBM39. Nat. Commun. 14, 5366 (2023). 10.1038/s41467-023-40254-5

31. Liebschner, D. et al. Macromolecular structure determination using X-rays, neutrons and electrons: recent developments in Phenix. Acta Crystallogr. D Struct. Biol. 75, 861–877 (2019). 10.1107/S2059798319011471

32. Afonine, P. V. et al. Real-space refinement in PHENIX for cryo-EM and crystallography. Acta Crystallogr. D Struct. Biol. 74, 531–544 (2018). 10.1107/S2059798318006551

33. Williams, C. J. et al. MolProbity: more and better reference data for improved all-atom structure validation. Protein Sci. 27, 293–315 (2018). 10.1002/pro.3330

34. Sastry, G. M. et al. Protein and ligand preparation: parameters, protocols, and influence on virtual screening enrichments. J. Comput. Aided Mol. Des. 27, 221–234 (2013). 10.1007/s10822-013-9644-8

35. Jacobson, M. P., Friesner, R. A., Xiang, Z. & Honig, B. On the role of the crystal environment in determining protein side-chain conformations. J. Mol. Biol. 320, 597–608 (2002). 10.1016/s0022-2836(02)00470-9

36. Jacobson, M. P. et al. A hierarchical approach to all-atom protein loop prediction. Proteins 55, 351–367 (2004). 10.1002/prot.10613

37. Søndergaard, C. R., Olsson, M. H. M., Rostkowski, M. & Jensen, J. H. Improved treatment of ligands and coupling effects in empirical calculation and rationalization of pKa values. J. Chem. Theory Comput. 7, 2284–2295 (2011). 10.1021/ct200133y

38. Lu, C. et al. OPLS4: improving force field accuracy on challenging regimes of chemical space. J. Chem. Theory Comput. 17, 4291–4300 (2021). 10.1021/acs.jctc.1c00302

39. Bowers, K. J. et al. Scalable algorithms for molecular dynamics simulations on commodity clusters. In Proc. 2006 ACM/IEEE Conference on Supercomputing (SC ‘06) (2006).

40. Halgren, T. New method for fast and accurate binding-site identification and analysis. Chem. Biol. Drug Des. 69, 146–148 (2007). 10.1111/j.1747-0285.2007.00483.x

41. Johnston, R. C. et al. Epik: pKa and protonation state prediction through machine learning. J. Chem. Theory Comput. 19, 2380–2388 (2023). 10.1021/acs.jctc.3c00044

42. Lipinski, C. A., Lombardo, F., Dominy, B. W. & Feeney, P. J. Experimental and computational approaches to estimate solubility and permeability in drug discovery and development settings. Adv. Drug Deliv. Rev. 46, 3–26 (2001). 10.1016/s0169-409x(00)00129-0

43. Veber, D. F. et al. Molecular properties that influence the oral bioavailability of drug candidates. J. Med. Chem. 45, 2615–2623 (2002). 10.1021/jm020017n

44. Hopkins, A. L. et al. The role of ligand efficiency metrics in drug discovery. Nat. Rev. Drug Discov. 13, 105–121 (2014). 10.1038/nrd4163

45. Deng, Z., Chuaqui, C. & Singh, J. Structural interaction fingerprint (SIFt): a novel method for analyzing three-dimensional protein-ligand binding interactions. J. Med. Chem. 47, 337–344 (2004). 10.1021/jm030331x

46. Bemis, G. W. & Murcko, M. A. The properties of known drugs. 1. Molecular frameworks. J. Med. Chem. 39, 2887–2893 (1996). 10.1021/jm9602928

47. Li, J. et al. The VSGB 2.0 model: a next generation energy model for high resolution protein structure modeling. Proteins 79, 2794–2812 (2011). 10.1002/prot.23106

48. Rogers, D. & Hahn, M. Extended-connectivity fingerprints. J. Chem. Inf. Model. 50, 742–754 (2010). 10.1021/ci100050t

49. Pérez, K. L. et al. BitBIRCH: efficient clustering of large molecular libraries. Digit. Discov. 4, 1042–1051 (2025). 10.1039/d5dd00030k

