## Supplementary Information for "Weak ligase-substrate complexes as templates for molecular glue discovery"

[*] These authors contributed equally.
[†] Correspondence: radoslav.enchev@crick.ac.uk
[‡] Present address: Department of Molecular and Cellular Biosciences, University of Cincinnati College of Medicine, Cincinnati, OH, USA

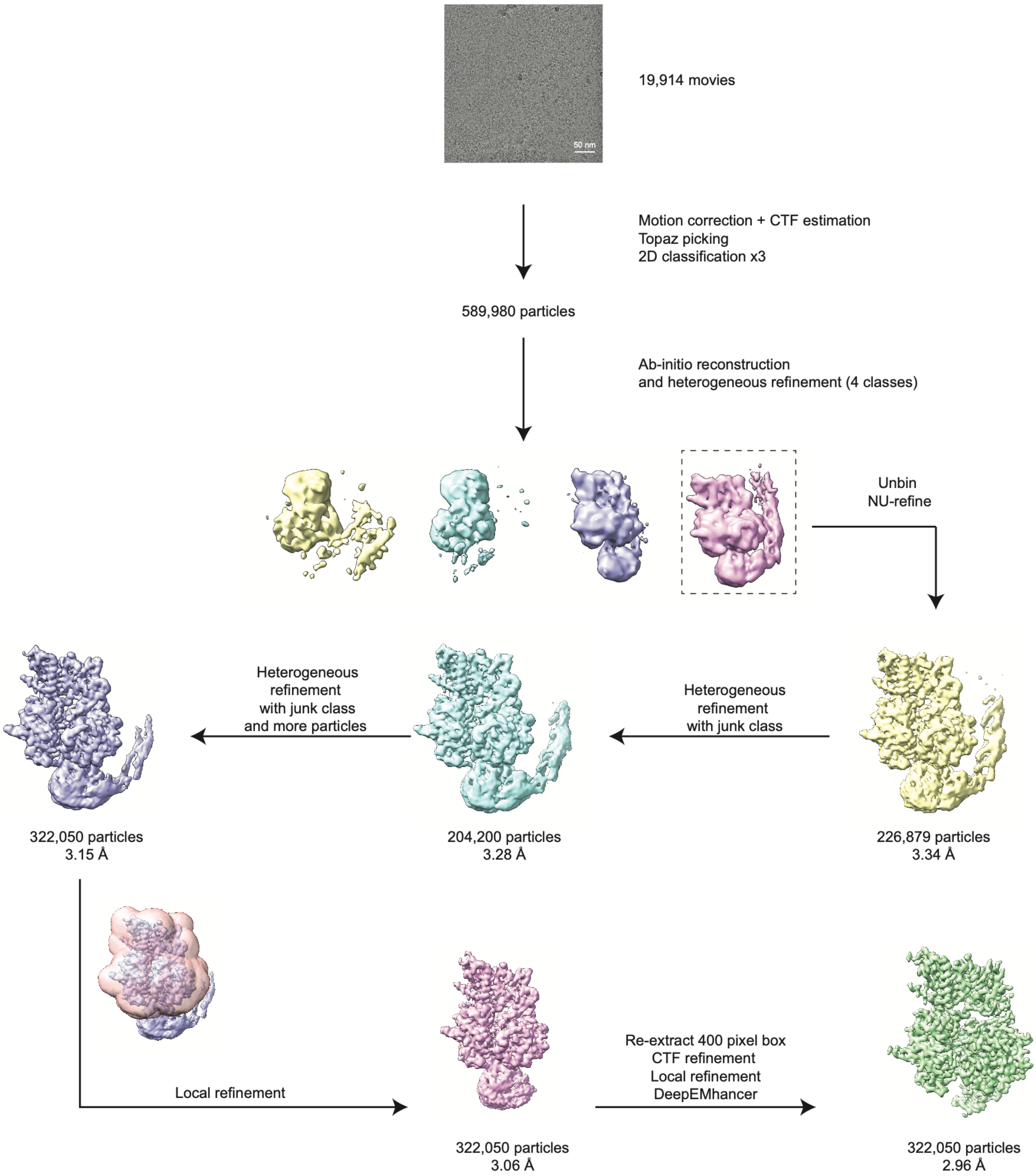


**Supplementary Figure 1. Cryo-EM data processing workflow for $CRL4^{DCAF15}$ Apo.**
Processing scheme for the apo dataset, beginning from a representative motion-corrected micrograph (scale bar, 50 nm). Particle numbers and global resolutions (FSC = 0.143) are given beneath each map.

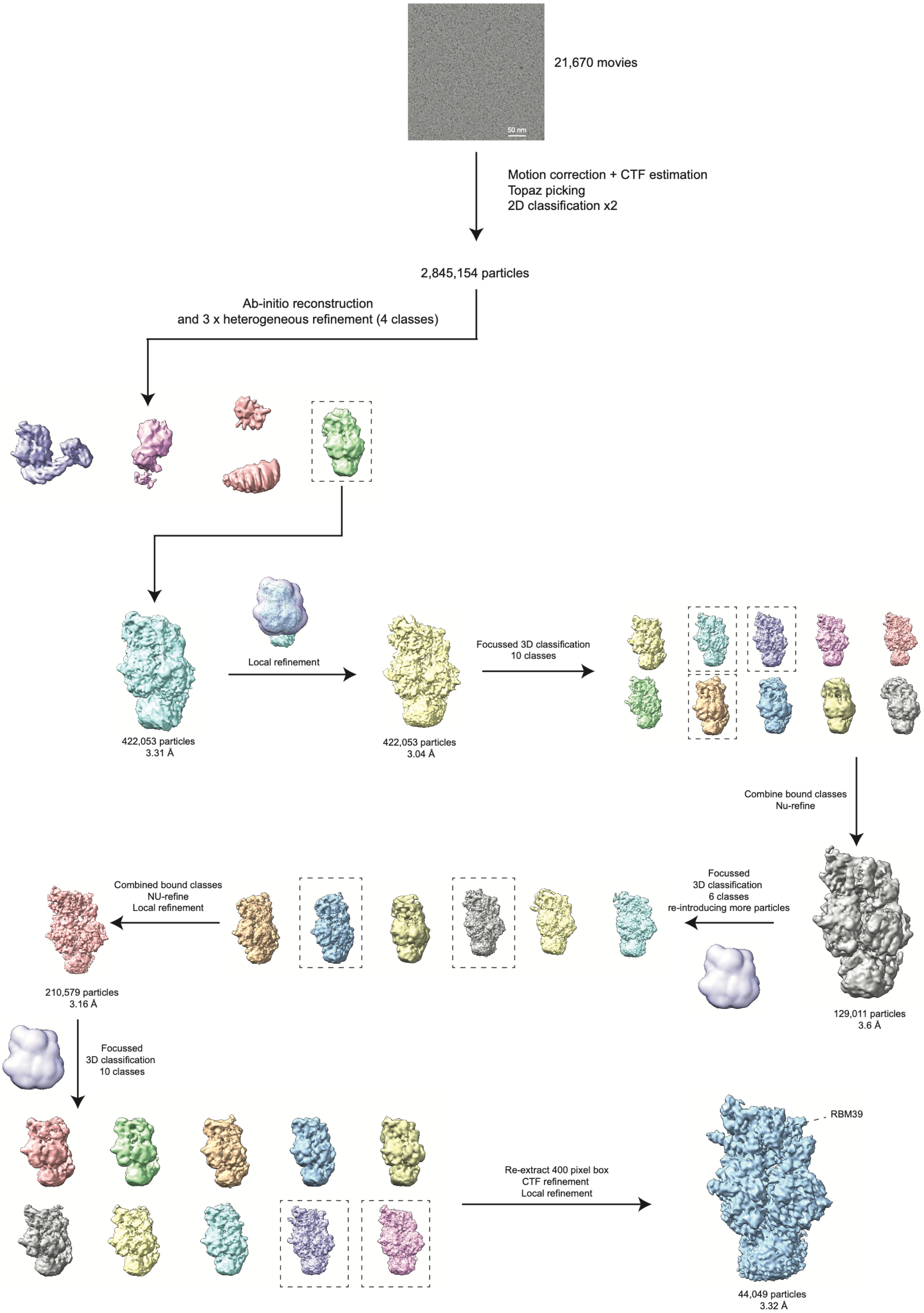


**Supplementary Figure 2. Cryo-EM data processing workflow for $CRL4^{DCAF15}$ and RBM39 by mass action.** RBM39 was added at 10 x the concentration of $CRL4^{DCAF15}$ (50 µM and 5 µM respectively). Processing workflow to classify the density map with RBM39 present.

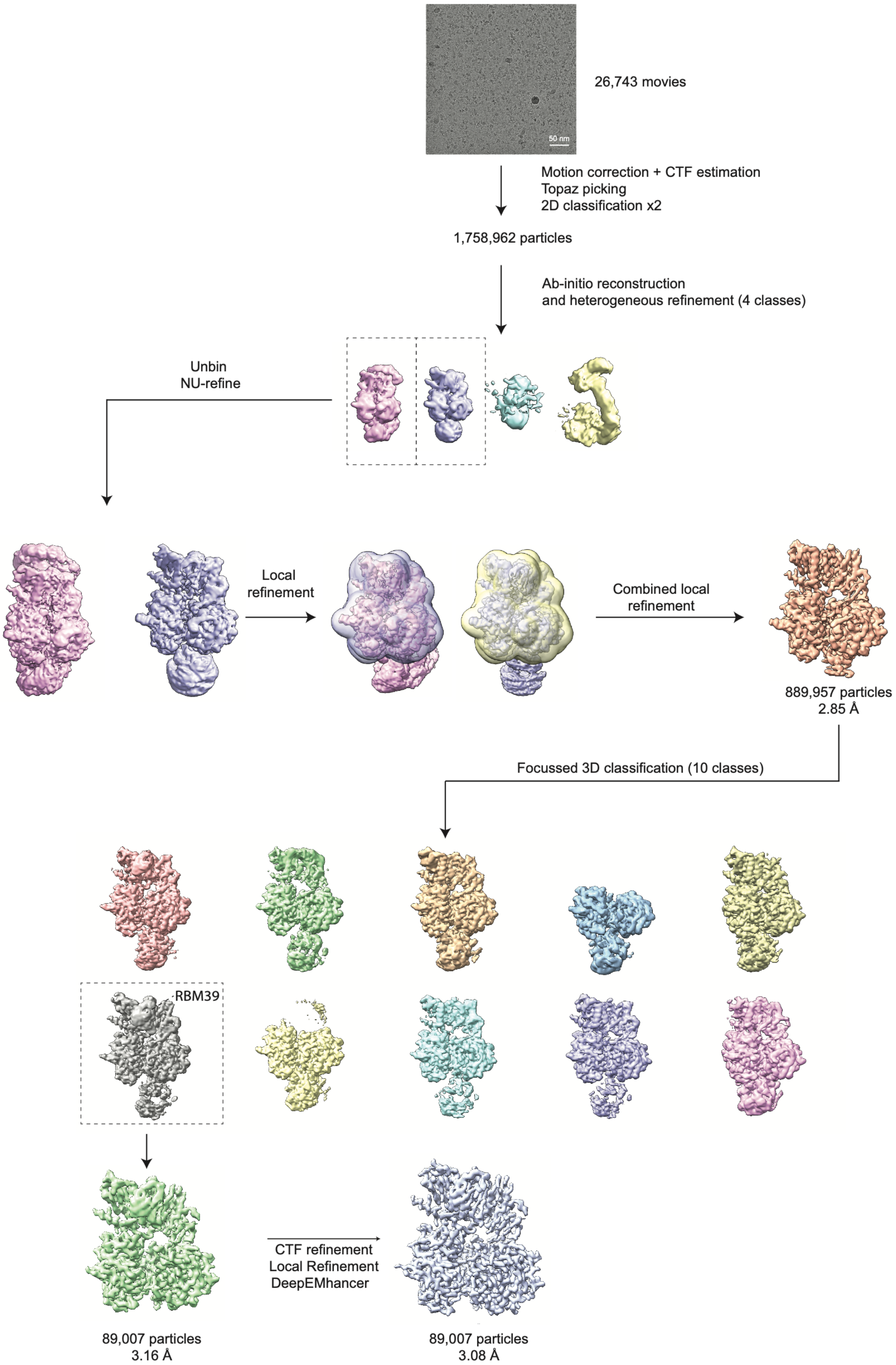



**Supplementary Figure 3. Cryo-EM data processing workflow for $CRL4^{DCAF15}$ and RBM39 crosslinked.** Sample was crosslinked with 2.5 mM BS3 before vitrification. Processing workflow to classify the density map with RBM39 present.

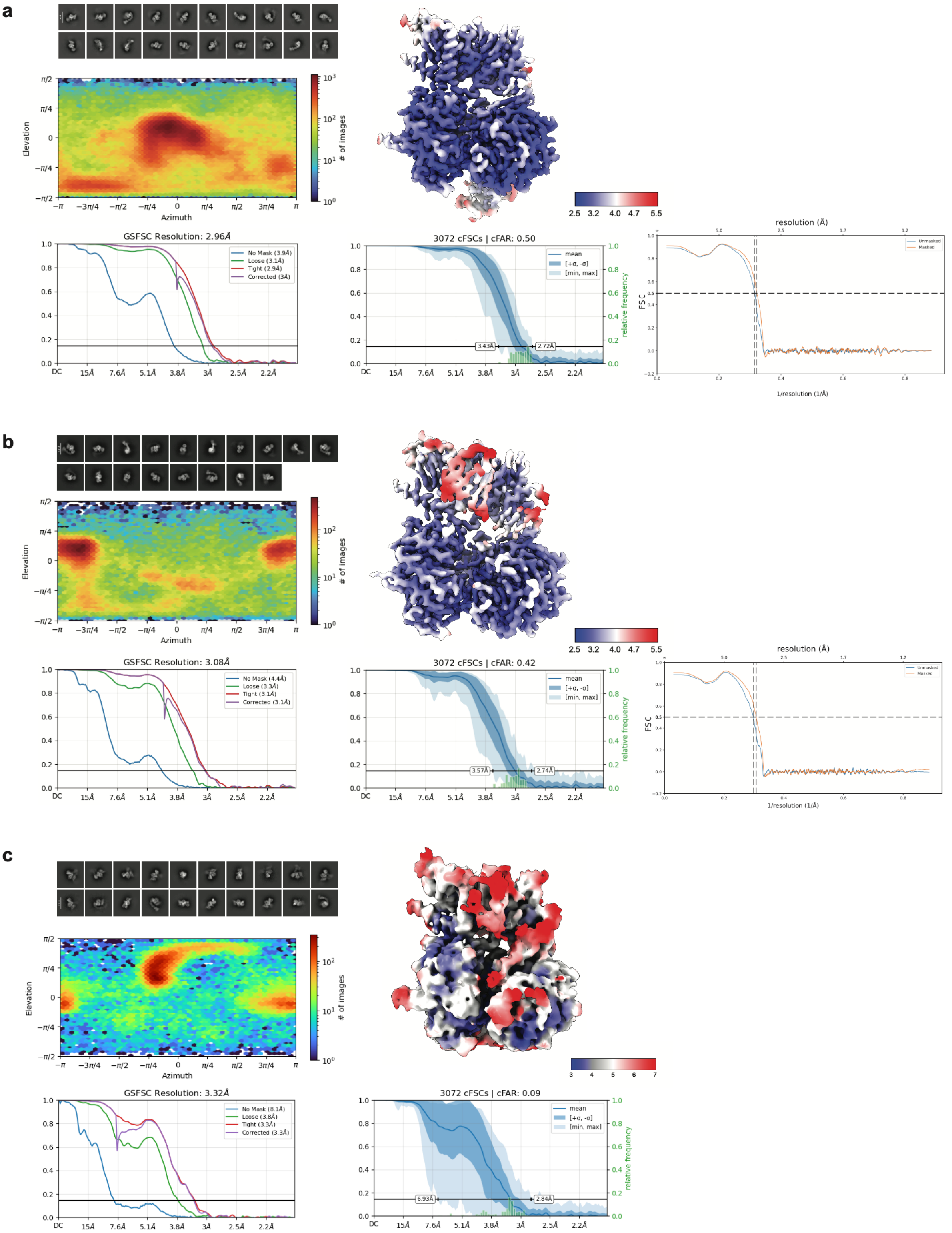


**Supplementary Figure 4. Map statistics for the three reconstructions.**
**a**, apo $CRL4^{DCAF15}$. **b**, crosslinked $CRL4^{DCAF15}$-RBM39. **c**, mass-action $CRL4^{DCAF15}$-RBM39. For each dataset, from top left: representative 2D class averages; the distribution of particle viewing directions as a function of azimuth and elevation, coloured by number of images on a logarithmic scale; the final map coloured by local resolution (colour bars in Å); gold-standard FSC curves calculated with no mask, a loose mask and a tight mask, together with the phase-randomisation-corrected curve, giving global resolutions of 2.96 Å (**a**), 3.08 Å (**b**) and 3.32 Å (**c**) at FSC = 0.143; and the distribution of 3,072 conical FSCs showing the mean, ±1 s.d. and the full range, giving conical FSC area ratios (cFAR) of

0.50 (**a**), 0.42 (**b**) and 0.09 (**c**). For **a** and **b**, model-to-map FSC curves calculated with and without a mask are shown additionally; no atomic model was built for the mass-action reconstruction, so no model-to-map FSC is available for c. The low cFAR for the mass-action reconstruction indicates pronounced anisotropy in viewing-direction coverage for this sample.

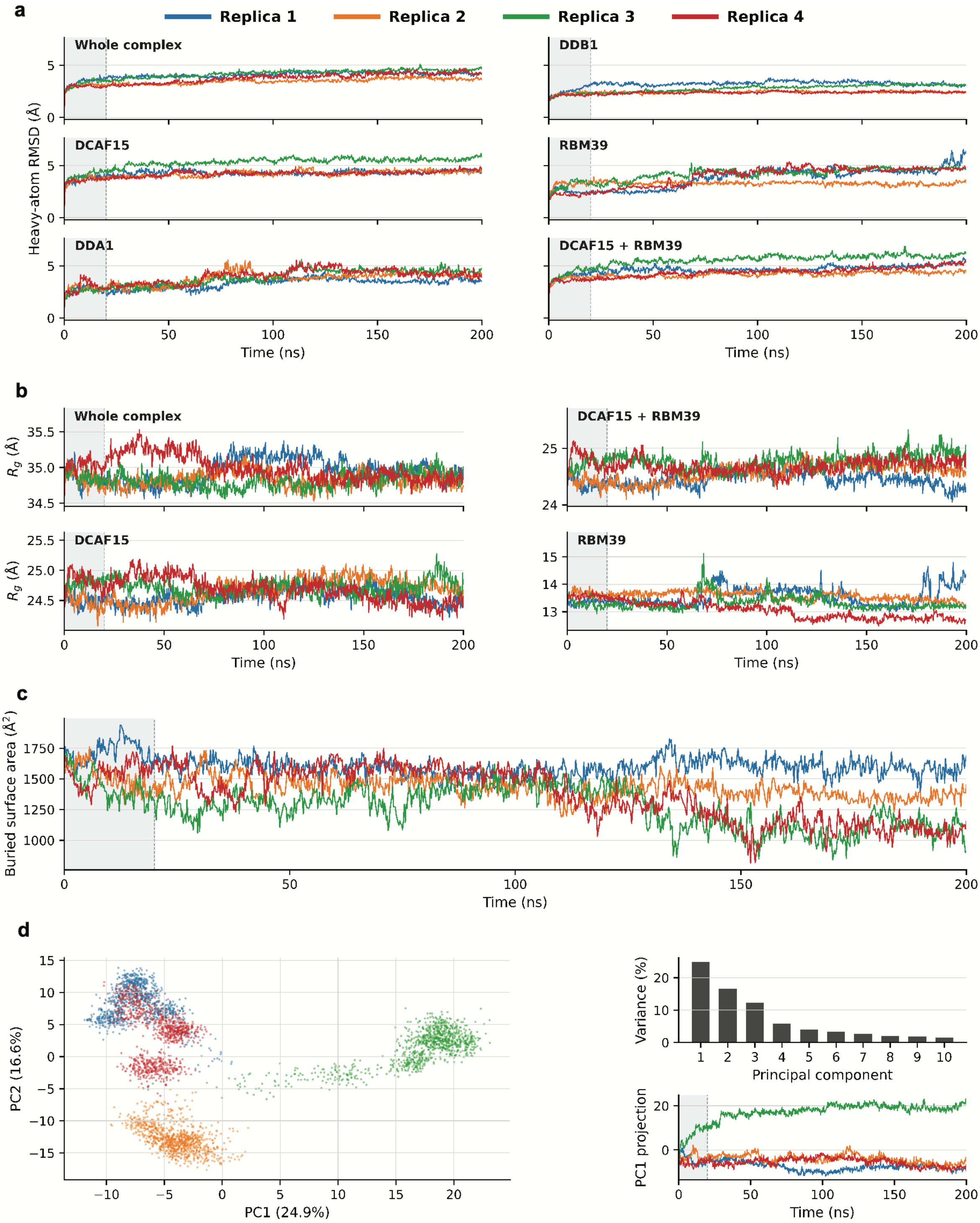



**Supplementary Figure 5. Stability of the glue-free DDB1(ΔBPB)-DDA1-DCAF15-RBM39 complex over four 200 ns replicas.** Replica 1 blue, replica 2 orange, replica 3 green, replica 4 red throughout. The shaded band in each time series is the first 20 ns, excluded from the averages quoted in the text as equilibration.

**a** Heavy-atom r.m.s.d. from the starting model, by region: whole complex, DDB1, DCAF15, RBM39, DDA1, and the DCAF15–RBM39 module.

**b** Radius of gyration over the same trajectories, for the whole complex, the DCAF15–RBM39 module, DCAF15 and RBM39.

**c** Buried surface area at the DCAF15–RBM39 interface over the four trajectories, computed per frame with the Shrake–Rupley algorithm in MDTraj (1.4 Å probe) as the solvent-accessible area of DCAF15 plus that of RBM39 minus that of the pair, halved to give one side of the interface.

**d** Principal component analysis over the DCAF15–RBM39 heavy atoms. Left, projection of every frame on the first two components, with the proportion of the total variance each carries given in parentheses on the axis labels. Right, variance explained by the first ten components, and the projection on PC1 against time.

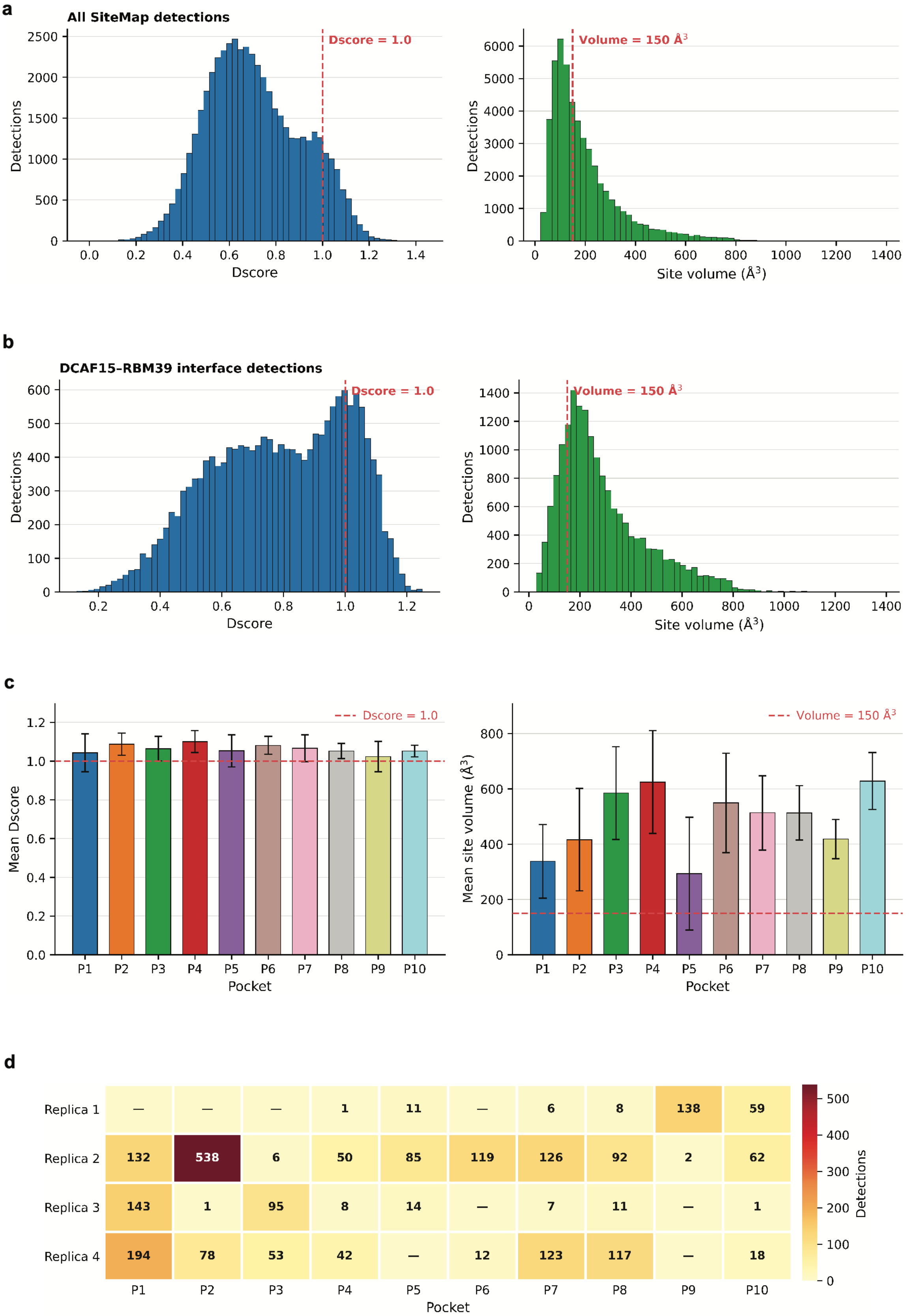


**Supplementary Figure 6. SiteMap detections across the ensemble and selection of the ten reported pockets.**

**a** Left, druggability score of every SiteMap detection over the four trajectories, with the retention threshold of Dscore = 1.0 as a red dashed line. Right, site volume of the same detections, with the retention threshold of 150 $Å^3$. **b** The same two distributions restricted to the 17,295 detections lined by residues from both DCAF15 and RBM39. Left, druggability score; right, site volume; thresholds as in (a).**c** Left, mean druggability score of each of the ten reported pockets, P1 to P10, in the order used throughout. Right, mean site volume of the same pockets. Whiskers span one standard deviation either side of the mean of the per-detection values within each pocket. **d** Number of detections contributed by each replica to each pocket, the colour scaling with the count. A dash marks a pocket not detected in that replica.

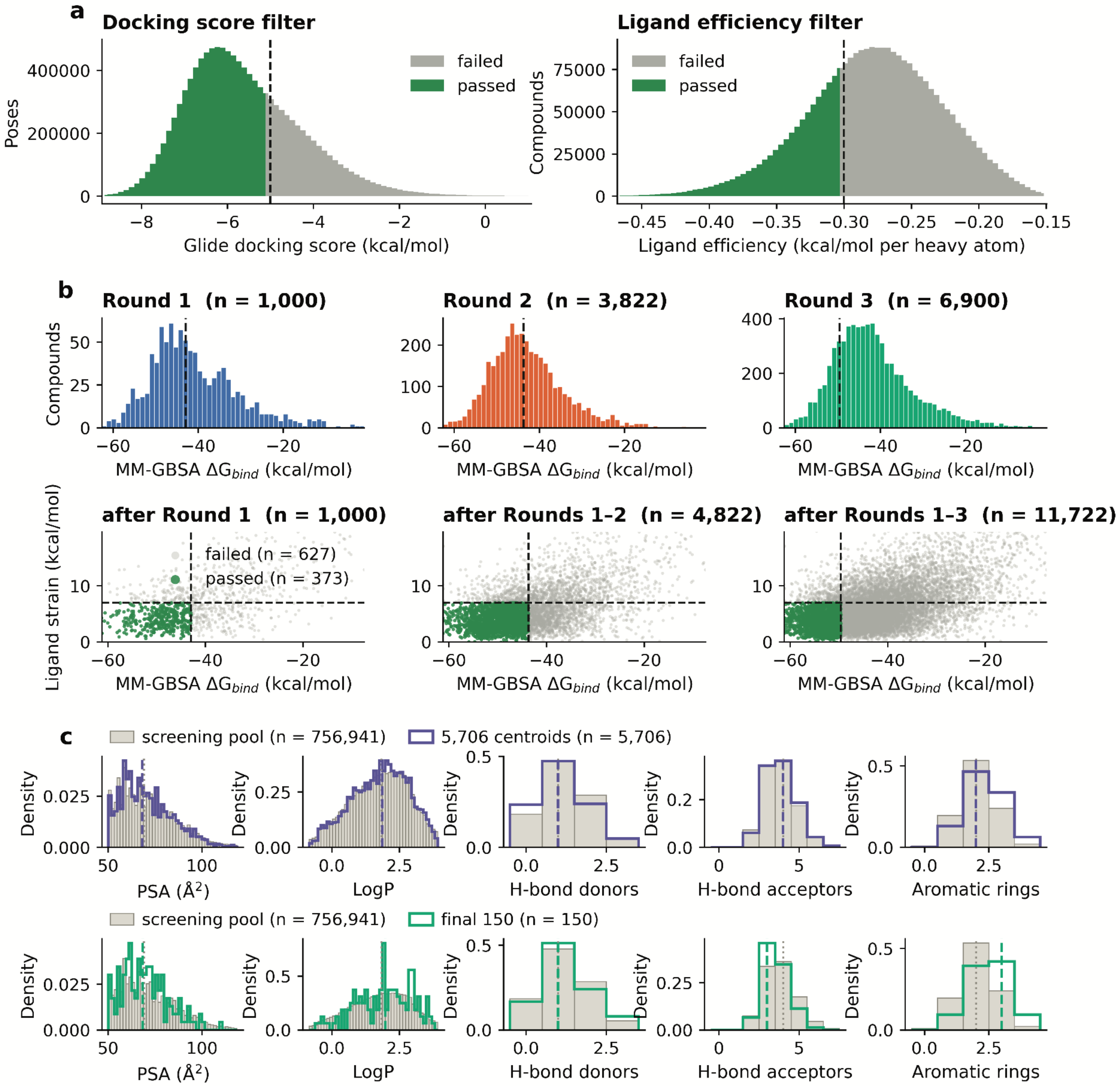



**Supplementary Figure 7. Filters and MM-GBSA rounds of the Pocket 1 campaign.**
**a** Glide docking score over all poses written (left) and ligand efficiency over the unique compounds (right). Dashed lines mark the cutoffs applied, −5 kcal/mol and −0.3 kcal/mol per heavy atom; green, retained; grey, removed. **b** MM-GBSA ΔG*bind* within each of the three rescoring rounds (top; n = 1,000, 3,822 and 6,900), the dashed line giving the binding-energy cutoff in force at that round. Ligand strain against ΔG*bind* for all compounds rescored up to and including that round (bottom; n = 1,000, 4,822 and 11,722), green for those meeting both the strain and binding-energy criteria. **c** Physicochemical character of the selection against the library it came from. Top, the 5,706 scaffold-cluster centroids taken to visual inspection (purple) against the 756,941 compounds of the filtered library (grey). Bottom, the 150 selected compounds (green) against the same library. Dashed lines represent medians.

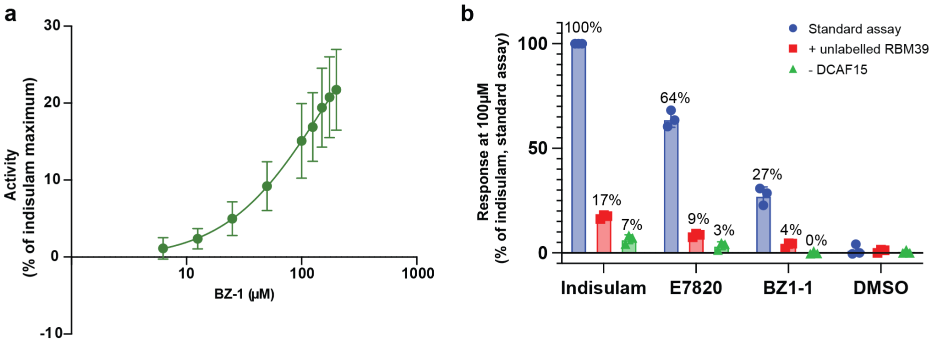


**Supplementary Figure 8. BZ-1 acts in a DCAF15-dependent manner. a** Dose-response for BZ-1 from three independent experiments sharing a common 3.75-200 μM titration series (n = 3). No plateau was reached within the tested range, so no $EC_{50}$ is reported; the response at 200 μM, the highest concentration tested, was 22.7 ± 6.1% of the indisulam maximum. **b** FRET competition experiment using unlabelled RBM39. Indisulam, E7820 and BZ-1, each at 100 μM, were tested under three conditions: the standard assay (10 nM DDB1(ΔBPB)-DDA1-DCAF15, 100 nM RBM39(241-327)-AlexaFluor 647, 1.5 nM Eu-Strep-Tactin); the same assay with 5 μM unlabelled RBM39-RRM2 added as a competitor, a 50-fold excess over the labelled protein; and the assay with the Strep-tagged DDB1(ΔBPB)-DDA1-DCAF15 subcomplex omitted, donor and labelled RBM39 present at their usual concentrations. Bars are the mean of three independent experiments. Responses are expressed as a percentage of the indisulam response in the standard assay. Adding unlabelled RBM39 or omitting DCAF15 removes most of the response for all three compounds, BZ-1 included.

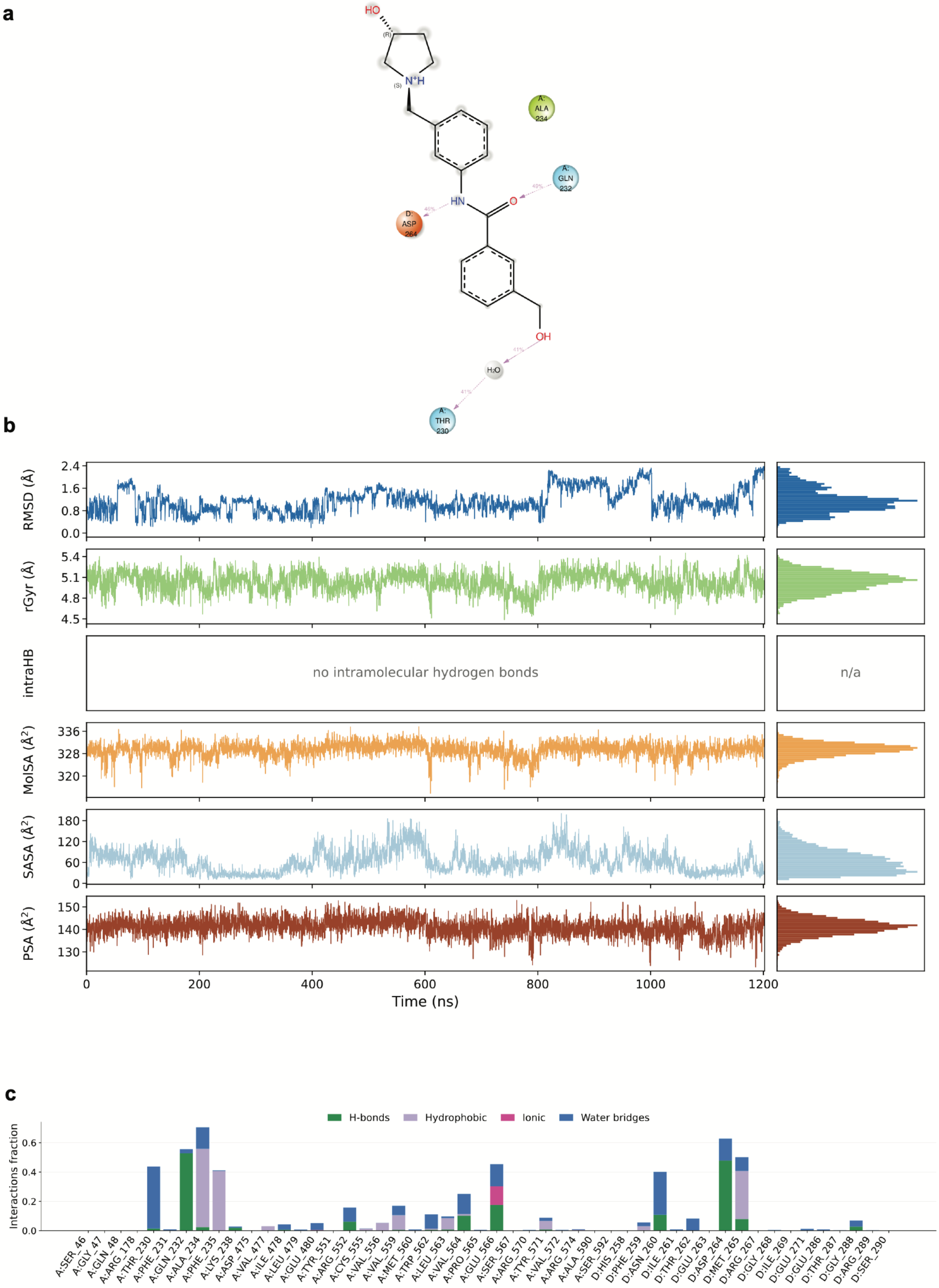


**Supplementary Figure 9. Molecular dynamics of the Pocket 1 weak hit, BZ-1 (Z2207174728), in six independent 200 ns replicas.** Frames were superposed on the protein atoms of the first frame of the first replica. Chain A is DCAF15 and chain D RBM39.

**a** Two-dimensional protein–ligand interaction diagram for the molecular dynamics ensemble. Percentages on the arrows are the fraction of frames in which the interaction is present. Only interactions persisting for more than 30% of the trajectory are drawn.

**b** Ligand properties over the trajectory, each with its distribution to the right. r.m.s.d., ligand heavy-atom r.m.s.d. relative to the first frame. rGyr, radius of gyration. intraHB, intramolecular hydrogen bonds, of which there are none in any replica. MolSA, molecular surface area at a 1.4 Å probe radius. SASA, solvent-accessible surface area. PSA, polar surface area.

**c** Fraction of frames in which each receptor residue is in contact with the ligand, stacked by interaction type: hydrogen bonds, hydrophobic contacts including π–π and π–cation, ionic interactions including salt bridges, and water bridges. A residue making more than one contact of a type in the same frame can exceed a fraction of 1.

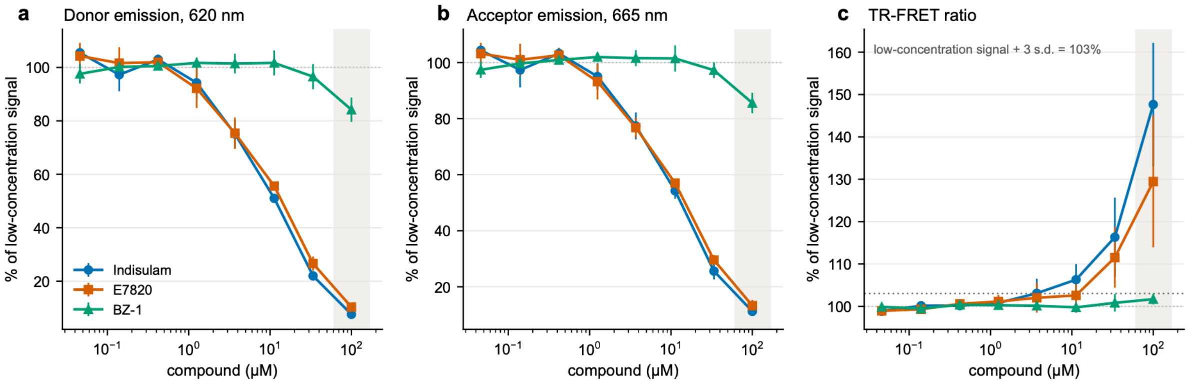



**Supplementary Figure 10. Compound-intrinsic optical interference at the top screening concentration.**
Indisulam, E7820 and BZ-1 titrated into wells from which the Strep-tagged DDB1(ΔBPB)-DDA1-DCAF15 subcomplex was omitted, with Eu-Strep-Tactin and RBM39(241-327)-AlexaFluor 647 present at their usual concentrations. No ternary complex can form under these conditions, so any change in signal reflects the compound's effect on the optics alone. **a** Donor emission at 620 nm. **b** Acceptor emission at 665 nm. **c** TR-FRET ratio. Each series is expressed as a percentage of its own low-concentration signal, the mean of its four lowest concentrations (0.046–1.25 µM), where the compound has no measurable effect on either channel; 100% therefore denotes no change, values below indicate suppression and values above indicate inflation. Points are means of n = 3 independent experiments on a shared eight-point grid (concentrations matched within 0.05 log units), error bars s.d. between experiments. Shading marks 100 µM, the top concentration screened. Dotted line in **c**, the low-concentration signal plus three standard deviations (103%). At 100 µM the two aryl sulfonamides suppress both emission channels to 8–13% of their low-concentration values, and because the two channels are not attenuated equally the ratio is inflated to 148 ± 15% (indisulam) and 130 ± 16% (E7820) in the absence of any ligase. BZ-1 attenuates both channels by about 15% at the same concentration and does so equally, leaving its ratio unchanged at 102 ± 1%.
